# Context reconfigures cerebellar inputs to facilitate flexible learning

**DOI:** 10.64898/2026.11.30.770336

**Authors:** Xirui Chen, Javier F. Medina

## Abstract

Neurons combine sensory and contextual signals through nonlinear mixed selectivity, a property thought to support flexible behavior by enabling the brain to learn different responses to the same stimulus. Yet how the composition of these mixed representations affects context-dependent learning remains unclear. Here, we address this question in the cerebellum, where classical theories emphasize granule-cell expansion recoding of mossy fiber inputs as a basis for learning. Using Neuropixels probes, we recorded activity in mossy fiber populations as the same visual stimulus was presented in two behavioral states: stationary and locomotion. We found that sensory and state signals were already nonlinearly mixed in mossy fibers, with locomotion often reconfiguring the responses to the visual stimulus rather than simply scaling them. Population analysis showed that the stimulus was equally decodable in both states, yet its representations became more distinct as the contribution of reconfigured responses increased. In a context-dependent discrimination task, replacing the visual stimulus with optogenetic mossy fiber stimulation shifted responses toward gain-like modulation and impaired discrimination and reversal learning, despite preserving robust associative learning in both states. Thus, the composition of nonlinear mixed-selectivity responses within population representations can have functional consequences for context-dependent learning, a key component of behavioral flexibility.

## Main

Flexible behavior requires the brain to solve a deceptively simple problem: the same stimulus can demand different actions in different contexts. A cue that should trigger a response in one behavioral state may need to be ignored in another, requiring neural circuits to distinguish not only what happened, but the conditions under which it happened^1^. Nonlinear mixed selectivity provides an attractive solution to this problem^2–4^. By allowing neurons to combine sensory inputs with behavioral or contextual variables, nonlinear mixed selectivity can create high-dimensional representations in which the same stimulus becomes separable across contexts^2,3,5,6^. Such context-dependent transformations can range from changes in response gain^7,8^ to more extensive reconfiguration, in which neurons respond only under particular conditions or change the temporal profile of their responses^9–11^. Yet how the composition of these diverse responses within a neural population influences context-dependent learning remains unclear.

The cerebellum offers a tractable circuit in which to ask how nonlinear mixed selectivity contributes to context-dependent learning. Classical Marr–Albus theories propose that granule cells transform mossy fiber (MF) inputs through combinatorial expansion recoding to facilitate pattern separation, allowing Purkinje cells to learn context-dependent responses^12,13^. Experimental studies have supported key elements of this framework, revealing convergence of distinct MF inputs onto granule cells^14–16^ and diverse, high-dimensional activity in granule-cell populations^17^, including trajectories that reorient across behavioral contexts^18^. Far less is known about how context influences the MF inputs from which granule-cell representations are built, even though recent population analyses have revealed rich, behaviorally structured MF activity^19–21^ and theory has stressed the importance of MF input organization for shaping the cerebellar representations that support learning^22–25^.

Here, we examined whether cerebellar MF inputs exhibit nonlinear mixed selectivity and whether the composition of their responses affects context-dependent learning. We combined high-density Neuropixels recordings with a deep-learning cell-type classifier^26^ to measure how identified MF populations encode the same visual stimulus in two behavioral states, stationary and locomotion. We then asked whether mice can use these behavioral states as contexts for cerebellar learning, training them to respond to the same visual stimulus in one state but not the other. Finally, we replaced the visual stimulus with optogenetic MF stimulation to alter the composition of MF responses and test the consequences for context-dependent learning.

### Locomotion modulates MF baseline activity

To understand how behavioral state influences sensory coding in cerebellar MFs, we used Neuropixels probes to record MF responses to a visual stimulus while mice were on top of a motorized cylindrical wheel that was either stationary (stationary state) or moving at constant speed (forced locomotion state). Prior to these recording sessions, mice were given forced locomotion training until they were able to perform step cycles reliably when the wheel was moving (average 5 cm/s; **Supplementary Video 1**). We recorded extracellular voltage signals along the wall of the primary fissure in the cerebellar cortex (**Fig. 1a**, left), and used a recently developed cell type classifier to identify MFs^26^. All MFs in our study could be distinguished from other neuron types in the cerebellar cortex based on their characteristic triphasic waveform (**Fig. 1b**), which is generated at the glomerulus where the MF terminal forms connections with downstream granule cells and Golgi cells (**Fig. 1a**, right). We only analyzed MFs that had high signal-to-noise ratio (n = 324 MFs; median SNR, 8.68; range, 3.57-24.90; **Extended Data Fig. 1g**), remained well isolated throughout the recording period and showed stable waveforms across the two behavioral states (**Fig. 1b,c**; **Extended Data Fig. 1**). Multiple MFs were simultaneously recorded in each session (median, 37; range, 23-57), which lasted about 40 minutes and included 120 stimulus presentations in 2 stationary periods interleaved with 2 locomotion periods (∼10 minutes per period, and 30 stimulus presentations per period; **Fig. 1c**).

**Figure 1.**
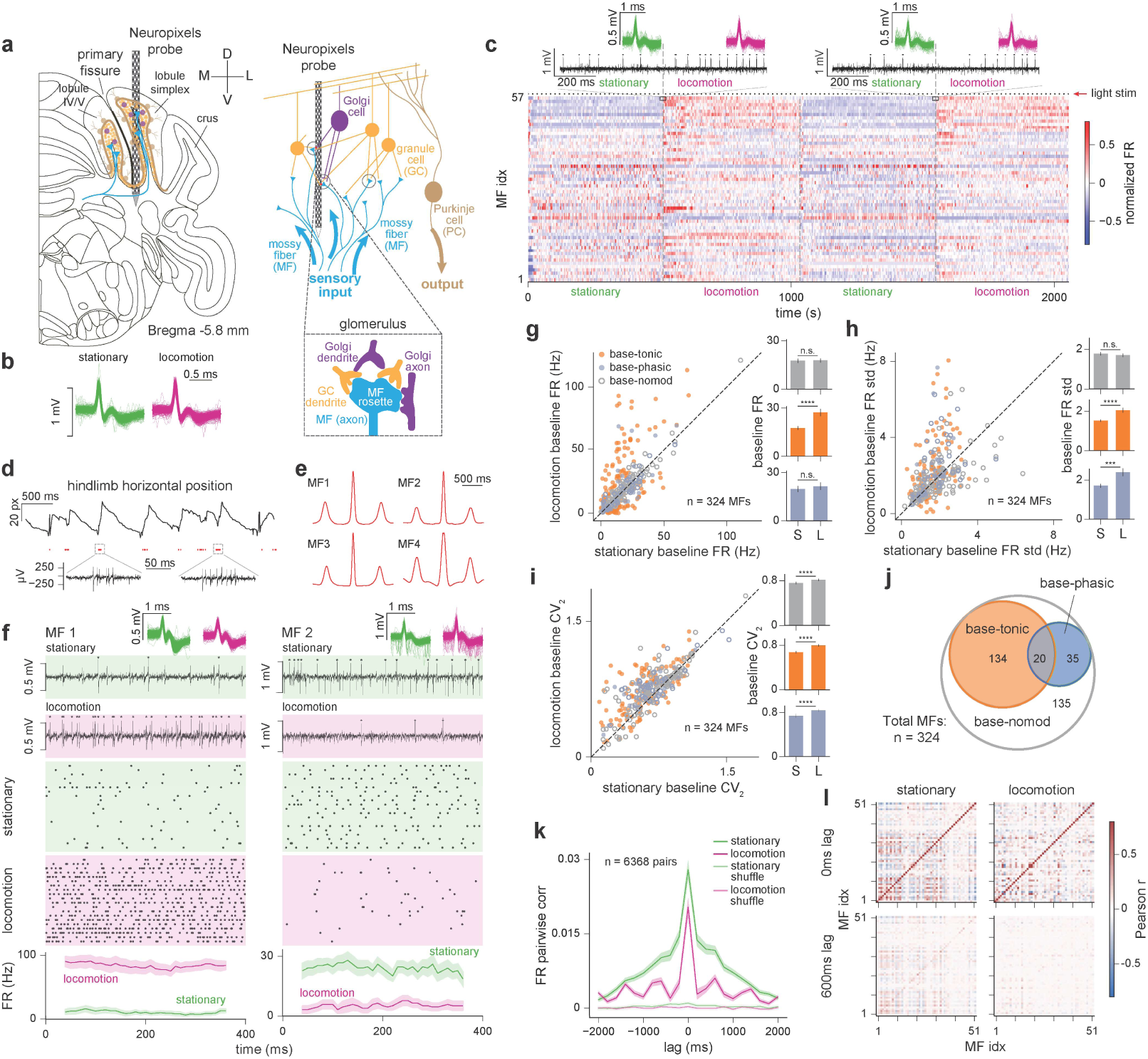
State-dependent differences in baseline MF activity. **a**, Left: recording sites with a Neuropixels probe positioned along the wall of the primary fissure in the cerebellar cortex (atlas section adapted from the Kim Lab brain atlas, kimlab.io). Right: circuit diagram showing MF terminals within the cerebellar glomeruli. **b**, Waveforms of an example MF during stationary (green) and locomotion (magenta) states. **c**, Population activity in a single recording session (n = 57 MFs). Top: Waveforms of an example MF in different state blocks. Middle: voltage traces from the example MF during 2 stationary-to-locomotion transitions. Bottom: normalized firing rates of all recorded MFs in the session. Vertical dashed lines indicate behavioral state transitions; black dots indicate light stimulus presentations. **d**, Example MF exhibiting phasic firing rate modulation during locomotion (‘base-phasic’ MF). Top: horizontal hindlimb position showing successive step cycles. Middle: spike raster. Bottom: example voltage traces of bursts. **e**, Autocorrelograms from 4 example ‘base-phasic’ MFs. **f**, 2 example MFs exhibiting tonic firing rate modulation during locomotion (‘base-tonic’ MF). Top: example voltage traces and waveforms (inset). Middle: spike rasters. Bottom: mean baseline firing rates during stationary (green) and locomotion (magenta) states. **g-i**, Scatter plots for individual MFs (left), and the corresponding summary bar plots (right) showing a comparison between the baseline activity in stationary and locomotion states for MFs in 3 baseline modulation categories (base-nomod, n = 135; base-tonic, n = 134; base-phasic, n = 55 MFs), including changes in baseline firing rate (**g**, two-sided paired t-test: p = 0.703, base-nomod; p < 0.0001, base-tonic; p = 0.286, base-phasic), baseline firing standard deviation (**h**, two-sided paired t-test: p = 0.341, base-nomod; p < 0.0001, base-tonic; p = 5.00×10^−4^, base-phasic), and baseline firing CV_2_ (**i**, two-sided paired t-test: p < 0.0001, base-nomod; p < 0.0001, base-tonic; p < 0.0001, base-phasic). Error bars in panels g-i indicate s.e.m. **j**, Venn diagram showing number of MFs meeting the base-phasic and base-tonic criteria; MFs meeting both (n = 20) were categorized as base-phasic. **k**, Mean firing rate correlation (absolute value) between all pairs of simultaneously recorded MFs (n = 6,368 pairs) in the stationary (green) and locomotion (magenta) states. Shading indicates s.e.m. **l**, Firing rate correlation matrices for MFs in an example session at 0-ms lag (top) and 600-ms lag (bottom) during stationary (left) and locomotion (right) states.

We first examined the impact of behavioral state on MF baseline activity, which provides the background for embedding stimulus information and is likely to affect sensory processing^27,28^. MF baseline activity differed substantially between stationary and locomotion states (**Fig. 1d-l**). Consistent with previous studies showing widespread locomotion-related activity throughout the cerebellar cortex^29–32^, we found a fraction of MFs phasically modulated by locomotion (base-phasic, **Fig. 1j**; n = 55), characterized by regular bursts phase-locked to the step cycle (**Fig. 1d-e**). We also found MFs showing state-dependent changes in sustained baseline firing without step cycle-associated bursts (base-tonic, **Fig. 1j**; n = 134), suggesting that MF activity can convey state information independent of discrete motor events (**Fig. 1f, j**). The baseline firing rate of base-tonic MFs could either increase (**Fig. 1f**, left) or decrease (**Fig. 1f**, right) during locomotion^21^, yet overall, their baseline activity was significantly higher in the locomotion state (**Fig. 1g**). Moreover, MFs fired more irregularly while mice were locomoting (measured by the standard deviation of the baseline firing rate and CV_2_, see Methods), including higher CV_2_ in MFs with no significant firing rate changes across states (**Fig. 1h-i**).

We typically recorded >30 MFs simultaneously, giving us an opportunity to examine their correlation structure. We found that locomotion was associated with a general decorrelation of population MF activity during baseline, shown as pairwise positive and negative correlations that were smaller and decayed significantly faster during locomotion (**Fig. 1k-l**; **Extended Data Fig. 2**), as reported for cortical populations^33,34^. Together, these results reveal that locomotion and stationary conditions are associated with distinct MF states that differ from each other with regard to the overall MF tone, firing rate variability and correlation timescale at the population level. Given that these changes in baseline activity can modulate the flow of stimulus information and impact coding capacity^27,33,35–38^, we next compared how MFs respond to the same visual stimulus in the two behavioral states.

### MF responses to visual stimulus are state-dependent

A substantial fraction of recorded MFs (n = 141/324 MFs) showed significant responses to the visual stimulus (a 425 ms light pulse) in at least one behavioral state. Individual MFs exhibited diverse response profiles, including increases or decreases in firing rate that could occur in one or both states (**Fig. 2a; Extended Data Fig. 3**). To quantify stimulus discriminability at the single-MF level, we computed response d′ values for all light-responsive MFs. Response d′ was significantly lower during locomotion than during the stationary state (**Fig. 2b**). This decrease in discriminability was associated with reduced response SNR (**Extended Data Fig. 4a**), driven by the elevated baseline variability during locomotion described above (**Fig. 1h,i**), rather than by weaker stimulus-evoked responses or reduced trial-to-trial reliability (**Extended Data Fig. 4b,c**). Despite this reduction in the discriminability of individual MF responses during locomotion, the visual stimulus was decoded equally well from MF population activity in the two states (**Fig. 2c**). This apparent discrepancy may be explained in part by two features of the population response: stimulus decoding depended on a small subset of highly informative MFs with comparable d′ values across states (**Extended Data Fig. 5a-c**), and noise correlations were reduced during locomotion, improving population coding efficiency (**Extended Data Fig. 5d-g**).

**Figure 2.**
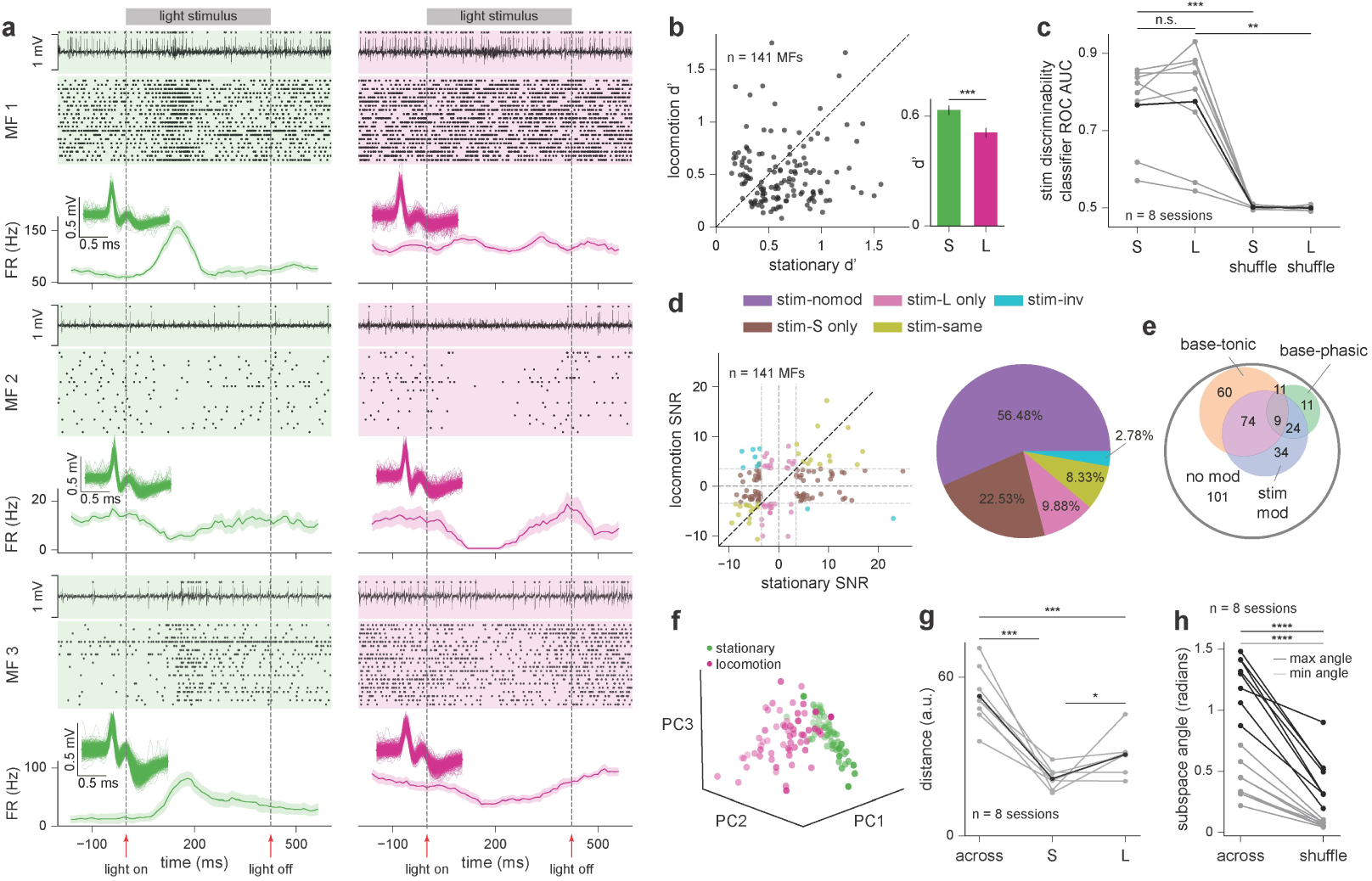
State-dependent differences in MF responses to visual stimulus. **a**, Responses of 3 example MFs in the stationary (left, green) and locomotion (right, magenta) states. Top: example voltage traces. Middle: spike rasters. Bottom: mean firing rate and example waveforms (inset). Grey rectangles show stimulus presentation periods. Vertical dashed lines and red arrows indicate light stimulus onset and offset. **b**, Left: d′ values in stationary versus locomotion states for all MFs responsive in at least one state (n = 141 MFs). Right: bar plots summarizing the changes in d’ (two-sided paired t-test: p = 7.83×10^−4^ stationary vs locomotion, n = 141 MFs). **c**, Decoding performance for discriminating between baseline and light stimulus presentation periods from MF population activity in the 2 states (two-sided paired t-test: p = 0.707 stationary vs locomotion; p = 2.47×10^−4^, stationary vs shuffle; p = 1.18×10^−3^, locomotion vs shuffle; n = 8 sessions). **d**, Left: Signal-to-noise ratio (SNR) of responsive MFs in stationary and locomotion states. Dashed lines indicate threshold SNR values used for defining a significant response. Right: Pie chart showing the fraction of non-responsive MFs (‘stim-nomod’), MFs with responses only in the stationary state (‘stim-S only’), MFs with responses only in the locomotion state (‘stim-L only’), MFs with responses in the same direction in both states (‘stim-same’), and MFs with responses in opposite directions in the two states (‘stim-inv’). Colors indicate response categories. **e**, Venn diagram showing overlap between MFs with different types of baseline and response modulation across states. **f**, MF population responses projected onto principal component (PC) space for an example session. Each dot represents the population response in one trial (green: stationary; magenta: locomotion). **g**, Mean Euclidean distance between MF population responses in individual trials within each state or across the 2 different states (two-sided paired t-test: p = 1.51×10^−4^, across states vs stationary; p = 1.30×10^−4^, across states vs locomotion; p = 0.0303, stationary vs locomotion; n = 8 sessions). **h**, Angles between stationary and locomotion population response subspaces (two-sided paired t-test: p < 0.0001, maximum angle; p < 0.0001, minimum angle; n = 8 sessions).

We then asked whether MF responses to the visual stimulus were similar in the two behavioral states. They were not. Although some MFs increased or decreased their firing rate in the same direction during stationary and locomotion periods, many responded selectively in only one state or even changed response direction across states (**Fig. 2d**). Moreover, most light-responsive MFs also showed baseline modulation by behavioral state (107/141 MFs; **Fig. 2e**), suggesting that individual MFs can carry both stimulus and state-related signals. This state dependence was also evident at the population level: responses to the same visual stimulus occupied distinct regions of PC space during stationary and locomotion states (**Fig. 2f**), with greater across-state than within-state distances and larger subspace angles than expected from shuffled controls (**Fig. 2g,h**). Although overt movements were associated with responses in a subset of MFs in the stationary state (**Extended Data Fig. 6a-f**), they could not explain the observed state-dependent response differences (**Fig. 2d**), which persisted after stationary trials with body movements were excluded from the analysis (**Extended Data Fig. 6g**). Together, these results show that behavioral state shapes MF sensory coding: the visual stimulus remains detectable at the population level, but it is represented by distinct patterns of MF activity during stationary and locomotion states.

### Nonlinear mixed selectivity of stimulus and state information in MFs

The state-dependent sensory code described above suggests that MF inputs may already combine sensory and behavioral state information through nonlinear mixed selectivity, a potential substrate for context-dependent cerebellar learning usually attributed to downstream granule cell transformations^12,13,18^. To test this possibility, we evaluated whether stimulus-evoked MF response dynamics showed nonlinear state-dependent differences, using analyses designed to detect interactions between behavioral state and the temporal structure of the stimulus response. Individual MF responses were highly heterogeneous (**Fig. 3a**), showing increases or decreases in firing whose peak times tiled the stimulus period and encoded stimulus time (**Extended Data Fig. 7**), but whose temporal profiles often differed markedly across behavioral states (**Fig. 3a,b**). When trial-averaged responses were projected into a low-dimensional space that captured variability in response direction and latency (**Fig. 3c; Extended Data Fig. 8**), many individual MFs occupied different positions during stationary and locomotion states (**Fig. 3d,e**). At the population level, stimulus-evoked activity unfolded along distinct trajectories during stationary and locomotion trials (**Fig. 3f**): across-state trajectories were more separated than within-state trajectories, showed lower similarity, and occupied different activity subspaces (**Fig. 3g-i**). Thus, behavioral state altered not only whether MFs responded to the visual stimulus, but also the temporal structure of stimulus-evoked activity in individual MFs and MF population trajectories.

**Figure 3.**
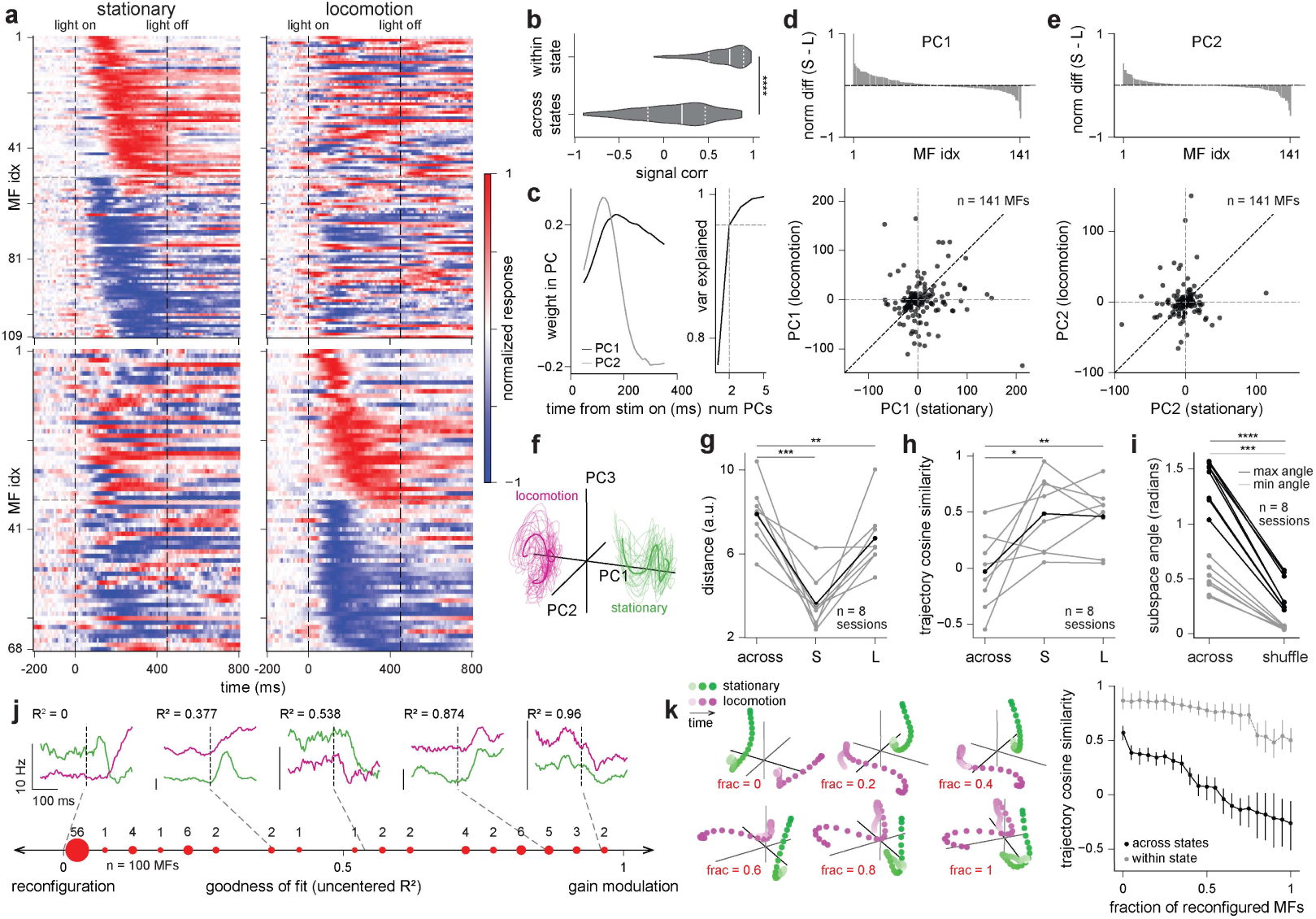
Nonlinear mixed selectivity and reconfiguration of MF sensory responses. **a**, Normalized mean responses of individual MFs in stationary state (left) and locomotion state (right). Black vertical lines indicate light onset and offset. Grey horizontal lines separate positively and negatively modulated MFs. MFs are sorted by peak response time in stationary state (top, n = 109 MFs) or locomotion state (bottom, n = 68 MFs). **b**, Comparison of individual MF signal correlation during stimulus presentation within vs across behavioral states (two-sided paired t-test: p < 0.0001, n = 141 MFs). Solid white lines show median, dotted white lines show 25 and 75 percentiles. **c**, Left: basis functions (loadings) of the first two principal components, capturing variability in the temporal profile of trial-averaged MF responses in both states. Right: variance explained by the first five PCs**. d**,**e**, Bottom: comparison of individual MF response projections on PC1 (**d**) and PC2 (**e**) across states (two-sided Pearson correlation test: PC1, r = 0.0199, p = 0.814; PC2, r = 0.0621, p = 0.465; n = 141 MFs). Top: corresponding normalized projection value differences (stationary - locomotion) for all individual MFs, sorted from most negative to most positive. **f**, Mean trajectory of the MF population response in PC space during stationary (green) and locomotion (magenta) trials of an example session, averaged across all trials (dark trace) or randomly selected subsets of trials (lighter traces). **g**, Mean distance between individual trial trajectories in PC space (two-sided paired t-test: p = 6.03×10^−4^, across states versus stationary; p = 5.54×10^−3^, across states versus locomotion; n = 8 sessions). **h**, Cosine similarity between centered trial-averaged trajectories in PC space (two-sided paired t-test: p = 0.0233, across states versus stationary; p = 6.13×10^−3^, across states versus locomotion; n = 8 sessions). **i**, Angles between stationary and locomotion subspaces defined by single-trial trajectories (two-sided paired t-test: p < 0.0001, max angle; p = 2.38×10^−4^, min angle; n = 8 sessions). **j**, Distribution of uncentered R^2^ values from fitting the individual responses of nonlinear mixed-selective MFs (n = 100) in locomotion state to their responses in stationary state with a non-negative multiplicative gain model (FR_L(t) = g·FR_S(t)). Circle size and number indicate the number of MFs in each specific uncentered R^2^ bin. Insets show mean firing rates around stimulus onset (black dashed line) in stationary (green) and locomotion (magenta) states for five example MFs spanning the range of uncentered R^2^ values. Grey dashed lines mark the exact uncentered R^2^ values of these example MFs. **k**, Left: example mean population trajectories in stationary (green) and locomotion (magenta) states in PC space for populations with different fractions of reconfigured MFs, assembled by progressively replacing MFs with the largest uncentered R^2^ values (‘gain modulated’ MFs) by MFs with the smallest values (‘reconfigured’ MFs). Right: cross-state trajectory similarity as a function of the fraction of reconfigured MFs. Error bars show 95% bootstrap confidence intervals.

We next used these response dynamics to identify and characterize nonlinear mixed selectivity in individual MFs. For each light-responsive MF, we analyzed single-trial responses across eight 50 ms bins spanning the first 400 ms stimulus period and found that approximately 70% of light-responsive MFs (100/141) exhibited nonlinear mixed selectivity^2,6^, defined by state-dependent changes in response size or response dynamics, or by response inversion across states (see Methods). We then asked what form this nonlinear mixed selectivity took by comparing each MF’s locomotion response to a multiplicative scaling of its stationary response, the signature of gain modulation^7,8,39^. The gain model poorly fit the responses of most nonlinear mixed-selective MFs (**Fig. 3j**), revealing a reconfiguration of their responses across states rather than a simple change in gain. To determine how this response reconfiguration contributed to population coding, we constructed MF populations with progressively increasing fractions of reconfigured MFs by gradually replacing gain-like MFs with those most poorly fit by the model. Reconfigured MFs were especially effective at separating the population response trajectories associated with the two behavioral states, causing cross-state trajectories to diverge as their representation in the population increased (**Fig. 3k**). Together, these analyses show that MF inputs to the cerebellum combine sensory and behavioral state information through different forms of nonlinear mixed selectivity, with response reconfiguration more common than gain-like modulation and particularly effective at separating state-dependent stimulus representations.

### Behavioral state provides a context for cerebellar learning

The observed state-dependent reconfiguration of MF sensory representations led us to ask whether stationary and locomotion states could serve as distinct contexts for cerebellar learning. We used eyeblink conditioning, a cerebellum-dependent task that requires MF inputs carrying sensory cue information^40,41^, to test whether the same light stimulus used in our recording experiments could acquire different behavioral meanings across the two behavioral states. Mice were trained in either the stationary or locomotion state with paired presentations of the light stimulus and an eye puff, and learning was measured as anticipatory eyelid closure before puff onset (conditioned response, CR; **Fig. 4a**). Mice gradually learned to make robust CRs in the trained state, but the probability and amplitude of these responses were strongly reduced when the same light stimulus was presented in the untrained state (**Fig. 4b,c,f**). This poor transfer was observed for both training histories despite state-dependent differences in learning rate and asymptotic performance (**Extended Data Fig. 9**). We next tested whether mice could use behavioral state more flexibly, to assign different behavioral meanings to the same sensory cue. When the light stimulus was paired with the eye puff in one state but presented alone in the other, mice learned to produce CRs selectively in the paired state and suppress them in the unpaired state, and they reversed this discrimination when the state-outcome contingencies were switched (**Fig. 4d,e,g; Extended Data Fig. 9**). Together, these results show that the cerebellum can use behavioral state as a context, allowing the same sensory cue to acquire different meanings and evoke a learned movement selectively in stationary or locomotion states.

**Figure 4.**
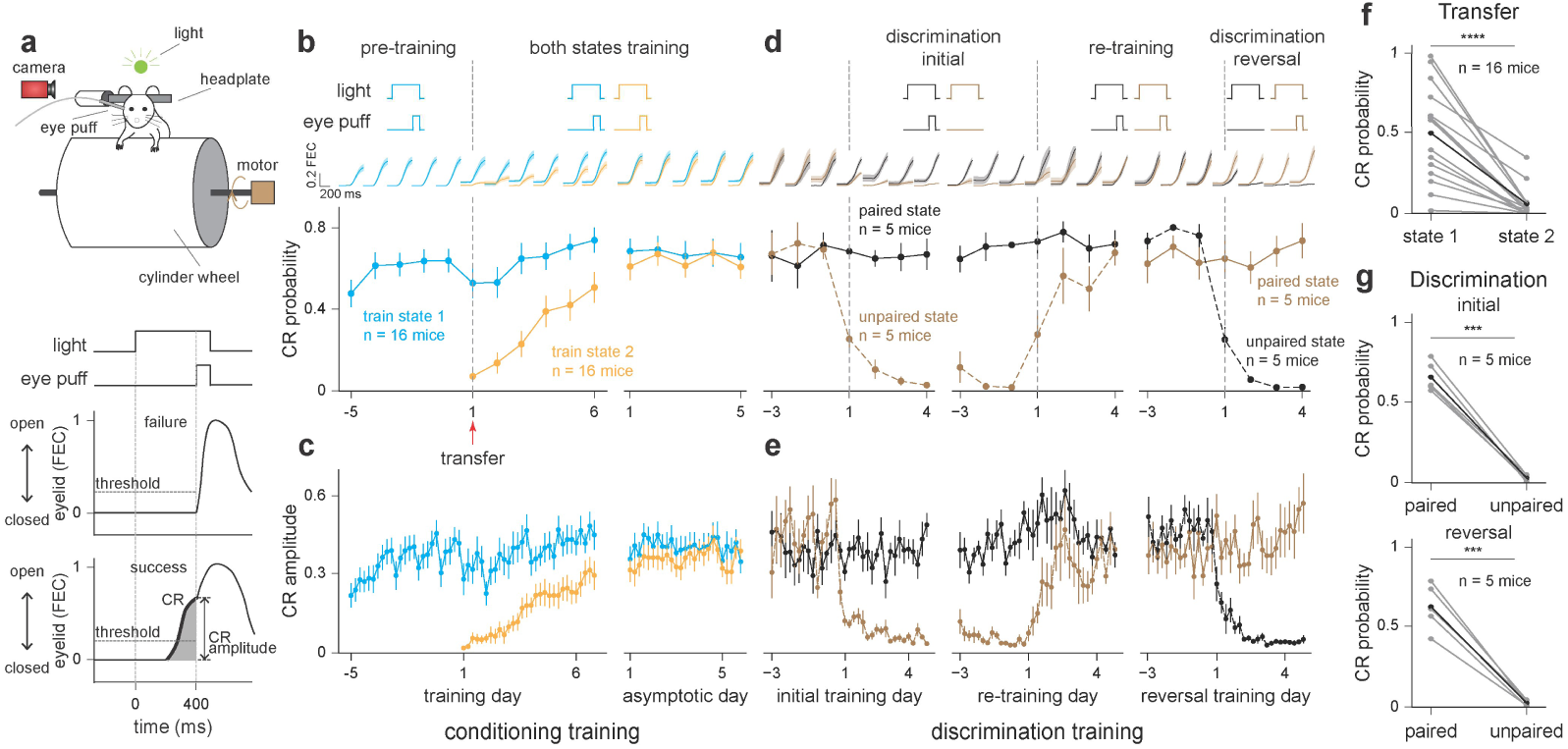
Behavioral state creates a discriminable context for cerebellar learning. **a**, Experimental setup for eyeblink conditioning task. Top: training apparatus. Bottom: training protocol. In each conditioning trial, a light stimulus was followed by an eye puff (400 ms interstimulus interval). A conditioned response (CR) was identified when the fraction of eyelid closure (FEC) exceeded a 20% threshold in the CR window (see Methods). A motor was used to rotate the wheel and control whether trials were given in stationary or locomotion states. **b**, Task performance during conditioning training and transfer test. Top: schematics showing the stimulus presentations in training trials for both behavioral states across training phases. Middle: mean eyelid movements on each training day, quantified as FEC averaged across mice trained in each state. Shade shows s.e.m. Bottom: CR probability for mice pre-trained in state 1 (blue) and subsequently trained in both state 1 (blue) and state 2 (orange). Vertical dashed line indicates the transfer day used to assess generalization across states. Error bars show s.e.m. **c**, Averaged CR amplitude across training phases for the same mice shown in **b**. Trials in each training day were divided into five consecutive bins and shown separately. Error bars show s.e.m. **d,e**, Same as **b,c** but for discrimination training, shown for the paired state in initial discrimination training (black) and the paired state in reversal training (brown). Left vertical dashed line indicates the first discrimination training day in initial training; middle vertical dashed line indicates the first day of retraining with paired trials in both states; right vertical dashed line indicates the first discrimination training day in reversal training. **f**, Comparison of CR performance in state 1 and state 2 on the transfer day (two-sided paired t-test: p < 0.0001, n = 16 mice). **g**, Comparison of CR performance in paired and unpaired states on the last 3 days of initial discrimination training (top, two-sided paired t-test: p = 1.16×10^−4^, n = 5 mice) and reversal discrimination training (bottom, two-sided paired t-test: p = 5.55×10^−4^, n = 5 mice).

### Impaired discrimination with direct MF stimulation as the cue

A central goal of our study was to test whether the composition of MF responses influences context-dependent learning, which requires a way to alter the MF activity evoked by the cue being discriminated. Direct stimulation of MFs, which can serve as a cue for cerebellar learning^42–44^, offered such a manipulation: whereas the light evokes state-dependent reconfiguration (**Fig. 3**), we expected direct MF stimulation to evoke more uniform responses across states (**Fig. 5a**). Because a larger proportion of reconfigured MFs increases the separation of cue representations across states (**Fig. 3k**), we predicted that mice would learn state-dependent discrimination, and reverse it, more effectively with the light than with direct MF stimulation as the cue.

**Figure 5.**
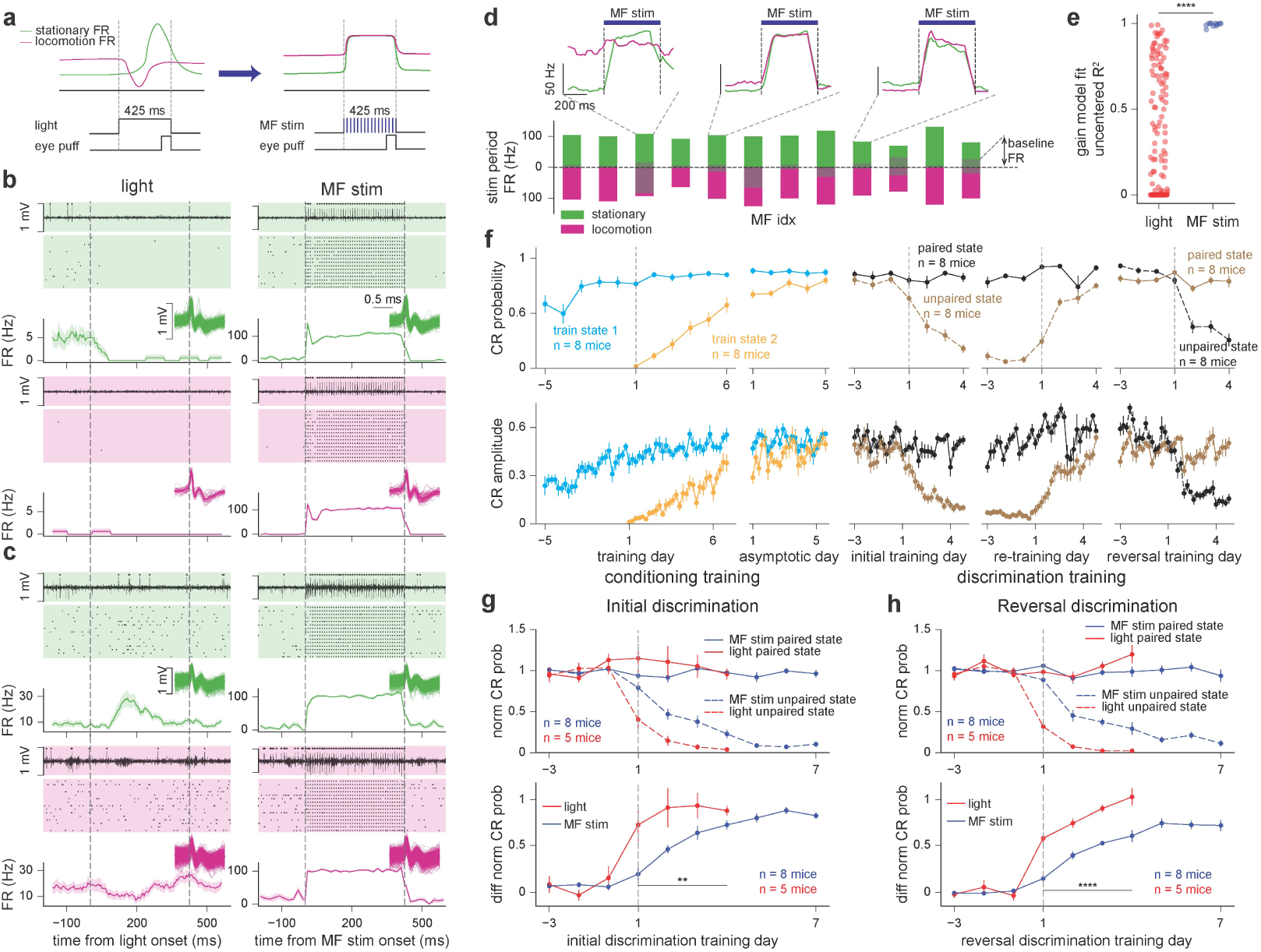
Replacing light stimulus with MF stimulation impairs discrimination. **a**, Expected MF responses in training trials with a light stimulus (left) or optogenetic MF stimulation (right). **b,c**, Responses of 2 example MFs, including raw voltage traces, spike raster, waveforms and mean firing rate traces (top to bottom) during the light stimulus (left) and during MF stimulation (right) in stationary (green) and locomotion (magenta) states. Vertical dashed lines indicate stimulus/stimulation onset and offset. **d**, Top: responses of 3 example MFs to optogenetic stimulation in stationary (green) and locomotion (magenta) states. Bottom: mean firing rate of individual MFs during the baseline period (grey) and optogenetic stimulation period (full bar). **e**, Uncentered R^2^ values from fitting locomotion state responses to stationary state responses with a non-negative multiplicative gain model for all light-responsive MFs (red, n = 141) and all optogenetic stimulation-responsive MFs (blue, n = 12; two-sided Mann-Whitney U test: p < 0.0001). **f**, CR probability (top) and CR amplitude (bottom) across training phases with MF stimulation, including conditioning (left) and discrimination (right). Error bars show s.e.m. **g,h**, Top: normalized CR probability across initial discrimination (**g**) and reversal discrimination training (**h**) for paired (solid) and unpaired (dashed) states in mice trained with the light (red, n = 5) or MF stimulation (blue, n = 8). Bottom: paired-unpaired difference in normalized CR probability for the same groups (two-factor linear mixed-effects model over training days 1-4, with stimulus type and training day (categorical) as fixed effects, and mouse as a random intercept; likelihood-ratio tests for stimulus type: initial discrimination, χ²(1) = 7.189, p = 7.34×10^−3^; reversal, χ²(1) = 29.315, p < 0.0001). Error bars show s.e.m.

To test whether direct stimulation evokes more uniform MF activity across states than the light does, we first compared the activity evoked by each cue in the stationary and locomotion states. In contrast to the heterogeneous and bidirectional light-evoked MF activity observed across stationary and locomotion states (**Fig. 3**), optogenetic MF stimulation drove purely excitatory responses whose temporal profiles were highly similar in the two states, often differing primarily in amplitude (**Fig. 5b-d**). Responses to MF stimulation were fit substantially better by the multiplicative gain model (**Fig. 3j**) than responses to the light (**Fig. 5e**; MF stimulation, n = 12 MFs, 10 of them nonlinear mixed-selective; light, n = 141 MFs, 100 of them nonlinear mixed-selective). Direct stimulation therefore altered the composition of state-dependent MF responses, evoking changes that were predominantly gain-like, with little reconfiguration.

Replacing the light with direct MF stimulation impaired state-dependent discrimination and reversal learning (**Fig. 5f-h**). In both training phases, the difference in CR probability between the paired and unpaired states was markedly smaller with MF stimulation than with the light (**Fig. 5g,h**). The impairment did not reflect a general failure to learn, since MF stimulation supported robust conditioning in both behavioral states (**Fig. 5f**). Thus, a manipulation that preserved basic associative learning substantially weakened the ability to respond differently to the same cue across contexts. This result matched our prediction and is consistent with the idea that context-dependent learning is easier when the cue being discriminated evokes MF responses that are reconfigured across states.

## Discussion

Our findings link context-dependent learning to state-dependent reconfiguration of cerebellar mossy fiber (MF) responses, a type of nonlinear mixed selectivity. Using Neuropixels probes together with a recently developed cell-type classifier^26^, we recorded the spiking activity of identified MF populations and found that the same visual stimulus evoked markedly different responses during stationary and locomotion states. Rather than simply changing in gain, many MF responses were reconfigured, altering their polarity or temporal profile and producing distinct population trajectories across the two conditions. In a discrimination task in which the same visual stimulus predicted different outcomes across states, mice learned to respond selectively in one state but not the other, and reversed this state dependence when the contingencies switched. Replacing the visual stimulus with direct optogenetic MF stimulation reduced response reconfiguration and impaired discrimination during both initial learning and reversal.

The discovery of nonlinear mixed selectivity in MF inputs shifts the starting point of computations traditionally associated with granule-cell expansion recoding to an earlier stage in the circuit. Classical Marr–Albus theories emphasized how granule cells combine MF signals to generate high-dimensional representations suitable for learning at Purkinje cell synapses^12,13^. Our findings extend this framework by showing that MF inputs to granule cells already encode complex interactions between sensory cues and behavioral state. Although locomotion-related activity has been documented in cerebellar granule cells^29^ and in MFs^21,30,32^, our recordings from identified MF populations reveal widespread nonlinear mixing of this activity with sensory information, adding context-dependent reconfiguration to the high-dimensional and behaviorally structured MF population codes described recently^20,21^. Given theoretical work on how MF input structure can shape granule-cell representations^23–25^, the extensive nonlinear mixing observed here could contribute to context-dependent reorientation of granule-cell trajectories, as recently observed during learning across distinct tasks^18^.

Nonlinear mixed selectivity is particularly useful when it allows the brain to distinguish the same sensory event across contexts while preserving information about the event itself^2,4^. Both properties were evident in our recordings: stimulus-evoked MF population activity followed distinct trajectories and occupied different subspaces during stationary and locomotion states, while the visual stimulus remained equally decodable in both states despite reduced discriminability of individual MFs during locomotion. Most MFs exhibiting nonlinear mixed selectivity showed response reconfiguration rather than multiplicative gain. The representational consequence of this distinction was evident in our population analyses: progressively replacing gain-like MFs with reconfigured MFs produced greater separation of stimulus-evoked trajectories across states. These findings suggest that the composition of nonlinear mixed-selectivity responses within a population matters: shifting the relative contributions of reconfigured and gain-like responses could tune the degree of context separation and, potentially, the balance between discrimination and generalization, a trade-off that depends on how mixed selectivity shapes the geometry of population representations^6,45,46^.

Reconfiguration of neural responses is unlikely to be the only way in which behavioral state shapes brain function. In the cerebellum, locomotion enhances associative learning, possibly by increasing MF tone and thereby amplifying cue-evoked granule-cell responses^44^, which is consistent with the higher baseline firing of base-tonic MFs that we observed during locomotion (Fig. 1g). Similarly, in visual cortex, locomotion increases the gain of sensory responses^8,39^, with consequences for behavioral performance^7,37,38^. Whereas this type of gain modulation may enhance performance and learning in general, reconfiguration of neural responses may contribute to learning that depends on context^2,4,11,18^. Consistent with this possibility, reducing reconfiguration with direct MF stimulation impaired discrimination across states, although other changes in MF responses may have also contributed to the deficit. Together, state-dependent changes in gain and reconfiguration could influence not only how well but also what the brain learns, a key component of behavioral flexibility.

## Methods

### Animals

All procedures were approved in advance by the Institutional Animal Care and Use Committees at Baylor College of Medicine. Experiments were performed in adult (> 8 weeks) C57BL/6J wild-type mice (The Jackson Laboratory, 000664; n = 24 mice) and Thy1-ChR2-YFP mice (line 18, B6.Cg-Tg(Thy1-COP4/EYFP)18Gfng/J, The Jackson Laboratory, 007612)^26,47^ (n = 11 mice) during the dark phase. Mice were housed on a reversed 12 h light/dark cycle (lights off, 8:00 AM; lights on, 8:00 PM) under standardized temperature and humidity. Mice were housed in groups of up to 4 before surgery and singly housed after surgery. Only male mice were included in this study. No statistical methods were used to pre-determine sample sizes, but our sample sizes are similar to those reported in previous publications^48^. Wild-type mice were used for eyeblink conditioning with pre-training in the stationary state (n = 8) or the locomotion state (n = 8), for discrimination training (n = 5) and for recordings with light stimulation (n = 3). Thy1-ChR2-YFP mice were used for eyeblink conditioning with MF stimulation (n = 8) and for recordings with MF stimulation (n = 3).

### Surgery

Surgical procedures were performed as described previously^41^. Mice were anesthetized with isoflurane (5% by volume in O_2_ for induction; 1.5-2% for maintenance; SurgiVet) and kept on a heating pad to maintain body temperature. Surgeries were performed under sterile conditions. Mice received preoperative analgesia (0.02-0.03 ml of 0.5% bupivacaine and lidocaine, subcutaneously at the incision site; 5mg/kg meloxicam, subcutaneously). A midline incision was made on the scalp, and obstructing muscle tissue was cleared from the skull. The skull was leveled into the stereotaxic plane (KOPF 468A) by aligning bregma and lambda. A custom-made stainless steel headplate was implanted and secured to the skull with two stainless steel screws (relative to Bregma: anteroposterior axis (AP), −0.3 mm; mediolateral axis (ML), +/-1.4 mm) and Metabond (Parkell). For electrophysiology recordings, a craniotomy was performed (relative to Bregma: AP, −5.6 mm; ML, +2.0 mm) to expose the cerebellar vermis and right anterior and posterior lobes. A custom-made plastic chamber was implanted with Metabond to surround the craniotomy. The dura was covered with a thin layer of biocompatible silicone (Kwik-Cast, WPI), and the chamber was subsequently filled with silicone adhesive (Kwik-Sil, WPI), covered by a plastic lid.

For MF optogenetic stimulation, a craniotomy was opened (relative to Bregma: AP, −5.6 mm; ML, +2.0 mm) and an optic fiber (Thorlabs FP200URT, 200 µm diameter) terminated in a ferrule (Thorlabs CFLF230) was implanted through the craniotomy. The craniotomy was covered with a thin layer of biocompatible silicone, and the fiber was secured with Metabond.

Mice were monitored until fully recovered from anesthesia and postoperative analgesia was given for three days.

### Forced locomotion training

Mice underwent 2 days of handling followed by 2-5 days of habituation before forced locomotion training. During habituation, mice were head-fixed on top of a cylinder wheel and allowed to run freely for 15–40 min. During forced locomotion training, a stepper motor (StepperOnline 17HS19-2004S1) was attached to the cylinder wheel via a rubber band to control the wheel movement. The motor output amplitude was set to a level sufficient to prevent mice from moving the wheel independently when the motor was energized. A high-speed camera (Allied Vision, 200 frames/s) recorded the right side of the body under infrared illumination. On the first training day, mice were given two 3 min sessions and one 5 min session. Sessions were separated by 3 min intervals during which the motor was de-energized. The motor speed was set to 2 cm/s at the beginning of the first session, then increased by 0.5 cm/s every 30 s until the mouse could no longer follow the wheel or until the end of the second session. Three speeds were then selected for the final session. Starting from the second training day, three speeds were selected based on the mouse’s running performance on the preceding day. Mice were given six 3 min training sessions, with 2 sessions at each speed, in ascending order of speed. A mouse was considered well trained when it could follow the wheel with a normal step cycle at one or more speeds. The speed at which the mouse performed best was used for all subsequent experiments.

### Extracellular recording

In each session, a Neuropixels 1.0 probe (IMEC^49^) was held by a manipulator (Narishige SMM-100), and was acutely inserted into the eyeblink hotspot in the cerebellar cortex (relative to Bregma: AP −5.6 mm, ML 2.0 mm; 2-3 mm from the surface) at a speed of 1 µm/s through a hydraulic microdrive (Narishige MMO-220A) while monitoring the electrophysiological signals. Following insertion, the probe was allowed to settle for at least 10 min before acquisition. The recording chamber was filled with artificial cerebrospinal fluid (CSF). Voltage signals were acquired using SpikeGLX and digitized at 30 kHz.

Mice completed forced locomotion training before recording sessions. During recording sessions, mice were head-fixed on the cylinder wheel with a motor attached. A green LED was positioned above the mouse to deliver light stimuli. After the probe had stabilized, mice were presented with 425 ms light stimuli while they were forced to either maintain stationary or locomote. Trials were delivered in blocks of 30 (inter-trial interval (ITI), measured between consecutive stimulus onsets: 15-30 s). All trials within each block were performed in the same behavioral state (stationary or locomotion). Each session comprised two stationary blocks and two locomotion blocks, presented in alternating order.

For recordings with MF optogenetic stimulation, only a craniotomy was opened and no fiber was implanted. In each session, a 200 µm diameter optical fiber (Thorlabs FP200URT) was held by a manipulator (Narishige BC-4), and was lowered to touch the surface of the cerebellum before the probe insertion. The fiber was ∼100 µm away from the probe insertion site. Light for triggering optogenetic stimulations was delivered through an analog-controlled, 473 nm laser (Chromalase V) connected to the fiber through a 200 µm diameter patch cables (ThorLabs M8b401). After the probe reached the final position, laser intensity was calibrated to trigger stable MF responses with no body movement (up to 2.4 mW, measured at the tip of the patch cable). This exceeds the conditioning power (0.1–0.13 mW) because the light was delivered through tissue from the cortical surface. In each MF stimulation trial, a 425 ms laser train (100 Hz, 2 ms pulse) was delivered. Each recording session comprised one stationary and one locomotion block with MF stimulation, and one stationary and one locomotion block with light stimulus.

### Eyeblink conditioning

Masking white noise was delivered in the background during all sessions. A high-speed camera and infrared illumination were positioned in front of the right side of the mouse’s face to record eyelid movements at 200 frames/s. The unconditioned stimulus (US) was a 25 ms nitrogen airpuff (ASI MPPI-3) delivered through a 23 gauge blunt needle placed ∼5 mm in front of the right cornea, resulting in 7-8 PSI intensities measured at the end of the needle. For the light-CS group, the conditioned stimulus (CS) was a 425 ms light stimulus delivered through a green LED positioned above the mouse. For the MF stimulation-CS group, the CS was a 425 ms MF optogenetic stimulation (100 Hz, 2 ms pulses). Light used to trigger optogenetic stimulations was delivered through an analog-controlled, 473 nm laser and a 200 µm-diameter patch cable connected to the implanted optic fiber. The laser intensity was set before the first conditioning session to be below the threshold for triggering eyelid movement (0.1-0.13 mW). The junction between the patch cable and the ferrule was covered with black insulating tape to prevent light leakage. Blue ambient illumination was used to further mask any remaining escaping light. The interstimulus interval between CS and US was 400 ms. The timing of stimuli was controlled by a custom Arduino-based device.

Mice received forced locomotion training before eyeblink conditioning training. At the beginning of each conditioning training session, mice received a brief airpuff to calibrate eyelid position measurements. In the pre-training phase, mice received daily training sessions consisting of 100 CS+US trials in only one state (stationary or locomotion). After conditioned response (CR) performance reached asymptote (CR percentage > 50% with fluctuations < 15% for three consecutive days or CR percentage > 30% with fluctuations < 20% for five consecutive days), mice progressed to conditioning training sessions comprising trials in both states. Trials were delivered in blocks of 30 CS+US trials. Each session comprised two stationary blocks and two locomotion blocks. These two types of blocks alternated. When CR performance reached an asymptote in both states, mice underwent discrimination training (initial training). Trials were delivered in alternating 20 trial blocks. Each session comprised four stationary blocks and four locomotion blocks. In the first discrimination training session, mice received CS+US trials in both the first stationary block and first locomotion block. For the subsequent three blocks in that session and for all remaining sessions, mice received CS+US trials in only one state (paired state) and CS-only trials in the other state (unpaired state). After performance reached an asymptote in both states, mice were retrained for conditioning in both states and discrimination training was repeated with the paired and unpaired states switched (reversal training). The order of the two contingencies differed across mice: three mice started discrimination training with locomotion as the unpaired state and two with stationary as the unpaired state. The mice trained on discrimination (n = 5) were a separate group from the mice used for pre-training.

### Data analysis

Analyses were conducted using custom scripts written in MATLAB (2021b) and Python (3.9.12).

### Behavioral data analysis

Eyelid position was computed for each video frame by counting the number of white pixels in a thresholded binary image of the eye and surrounding furs, based on the methods described previously^41^. Raw pixel counts were normalized to fraction of eyelid closure (FEC), scaled from 0 (full open, defined as the largest eyelid opening in the session) to 1 (full closed, defined as the smallest eyelid opening in the session). Trials with a baseline FEC larger than 0.6 or a baseline FEC fluctuation (maximum minus minimum FEC during the baseline period) larger than 0.2 were excluded from analyses. CR amplitudes were computed as:

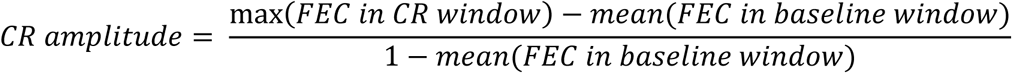

Where the baseline window was the 200 ms preceding CS onset. The CR window was the last 10 ms before US onset on CS+US trials, the latest period not yet contaminated by the unconditioned response (UR). On CS-only trials, which contain no UR, the CR window was the 400 ms starting at the time the US would have been delivered. Trials with a CR amplitude larger than 0.2 were defined as CR trials. For the discrimination training phase, CR percentage was defined as the fraction of CR trials among all analyzed CS+US trials for the paired state and the fraction of CR trials among all analyzed CS-only trials for unpaired state. For all other training phases, CR percentage was computed from all analyzed trials.

To assess the transfer capability, we compared the CR percentage across states in the first conditioning training session containing both states. To assess the overall discrimination capability, we grouped all trials from discrimination training sessions with asymptotic performance and compared the CR percentage between states. To compare the discrimination performance between light-CS group and MF stimulation-CS group, we combined data from both discrimination contingencies (stationary state extinction or locomotion state extinction) and normalized the CR percentage for each mouse and each discrimination contingency, separately for each state. The normalization was done by dividing the CR percentage of each session by the mean CR percentage of the three sessions preceding the discrimination training. We then calculated the difference in normalized CR percentage between paired state and unpaired state in each session. A two-factor linear mixed-effects model (statsmodels.formula.api.mixedlm, statsmodels 0.14.4; fitted by maximum likelihood, reml=False), with stimulus type and training day (categorical) as fixed effects and mouse as a random intercept, was fit to training days 1-4 of each discrimination phase. The main effect of stimulus type on discrimination performance was assessed using likelihood-ratio tests comparing models with and without stimulus type.

### Step cycle characterization

During forced locomotion, 7 s videos were recorded from a high-speed camera placed at the right side of the mouse’s body. Right forelimb and hindlimb positions were tracked using DeepLabCut^50^, which was trained with 320 frames from four videos. Hindlimb horizontal coordinates were used to characterize the step cycle. The duration of the step cycle was estimated from the time between successive hindlimb position peaks (∼0.7 s).

### Spike sorting and unit identification

Following data acquisition, automatic spike sorting was performed using Kilosort 2.5^51,52^ (n blocks for registration = 0, threshold = [7, 7], lambda = 4, AUC for split = 0.9). Automatic unit merging, cell type identification and layer identification were conducted by Phyllum^26^. Units identified as MFs were subsequently curated manually using the following criteria: 1) a stable triphasic waveform throughout the session; 2) unit signal-to-noise ratio (SNR) >3.5; 3) a relatively stable firing rate across blocks within a given behavioral state; 4) for multiple units recorded in the same channel, these units should have visible waveform and firing pattern differences, showing no strong anticorrelations in cross-correlograms. Spike times of selected units were then extracted and plotted on the raw voltage traces. Units with noisy baselines in raw voltage traces and units that have more than 5% missing spikes in plotted traces were excluded.

### Baseline firing rate and variability analysis

To calculate the baseline firing rate of individual MFs in each state, a 100 ms window was randomly sampled from each ITI (between 1 s and 13 s after stimulus onset). Baseline activity was sampled from this 12 s window to obtain a long period of activity away from stimulus presentation, whereas shorter baseline windows (−5,000 to −200 ms in the response selectivity analysis; −1,200 to −200 ms in the signal correlation analysis) were used to obtain single-trial and local estimates of baseline activity. Firing rates were averaged across all ITIs, and this random sampling procedure was repeated 100 times. Baseline firing rate was defined as the mean across repetitions, and baseline firing standard deviation as the standard deviation across repetitions. Baseline firing regularity was assessed by CV_2_^53^:

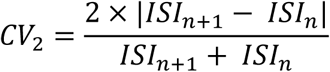

Where ISI denotes the inter-spike intervals between consecutive spikes. We computed CV_2_ by taking all ISIs within each ITI.

### Classification of baseline modulation types

MFs were assigned to three categories based on locomotion-induced modulations in baseline activity. Base-phasic MFs were characterized by high irregularity and phasic bursts aligned with the step cycle. Firing irregularity was quantified using coefficient of variation (CV):

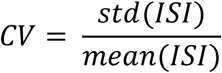

CV was computed from all ISIs within each ITI. MFs with a CV >1.5 were considered irregular and included as candidate base-phasic MFs. Phasic bursting was identified from a secondary peak in autocorrelograms at around +/-0.7 s. Candidate MFs were categorized as base-phasic if the secondary peak had a prominence >2, a width >75 ms, and a peak firing rate >30 Hz. The baseline firing rate was computed by taking only the inter-burst-intervals (IBIs) for base-phasic MFs. Bursts were detected using Poisson Surprise method: we first computed the mean firing rate in each ITI. Beginning with the first three spikes, we measured the total time interval and computed the probability of observing at least that many spikes in this duration based on Poisson distribution by chance. If the probability <0.05, the window was extended to include the next spike and the test was repeated. The burst boundary was set at the last spike where the test remained significant. Overlapping bursts were merged. Time periods between bursts within an ITI were defined as IBIs. IBIs <110 ms were excluded. For base-phasic MFs in the locomotion state, we computed the baseline firing rate and firing standard deviation using the same random sampling procedure as above, restricted to IBIs.

MFs that were not classified as base-phasic were classified as base-tonic if the absolute difference in baseline firing rate between stationary and locomotion states exceeded twice the sum of the baseline firing standard deviations in the two states. Base-phasic MFs were tested against the same criterion using their IBI-based firing rates; MFs meeting both the base-phasic and base-tonic criteria (n = 20) were categorized as base-phasic, so that the three categories were mutually exclusive. The remaining MFs, which showed neither phasic nor tonic modulation, were categorized as base-nomod.

### Baseline pairwise correlation analysis

Within each ITI, the 12 s baseline window (1–13 s after stimulus onset) was divided into 120 non-overlapping 100 ms time bins. Number of spikes was counted within each time bin. Spike count vectors were mean-subtracted within each baseline window and then concatenated across ITIs. For shuffle controls, ITI indices were randomly permuted independently for each MF. Pairwise correlations were computed for each simultaneously recorded MF pair as the Pearson correlation coefficient (scipy.stats.pearsonr, SciPy 1.13.1) between spike count vectors of these two MFs. Crosscorrelations were computed at lags from −2,000 ms to +2,000 ms in 200 ms increments, by shifting the spike count vector independently within each ITI.

### Trial selection

Trials with detectable eyelid movements during stimulus presentation periods were excluded for subsequent analyses to minimize movement-related artifacts. To define trials with eyelid movement, eyelid traces were first filtered using a second-order Butterworth low-pass filter with a 15 Hz cutoff frequency. The cutoff frequency was normalized to the Nyquist frequency, yielding a normalized cutoff of 0.15. Filtering was applied using forward-backward zero-phase filtering (scipy.signal.filtfilt). FEC was then computed from the filtered eyelid trace. The early stimulus presentation period was defined as the first 75 ms after stimulus onset. Trials were defined as containing detectable eyelid movements if the maximum FEC during the stimulus presentation period >0.1 and the difference between maximum FEC in early stimulus presentation period and late stimulus presentation period >0.05.

### Light stimulus response identification and categorization

To assess the light-evoked MF responses, we computed firing rates by counting spikes in a 100 ms sliding window (10 ms step) spanning the 12 s baseline window before stimulus onset and the 600 ms after stimulus onset. Firing rates were averaged across trials, separately for each behavioral state. The mean baseline firing rate was subtracted from firing rates in all windows entirely falling within the first 400 ms of stimulus presentation period (window onset after stimulus onset, window offset before 400 ms after stimulus onset) to obtain the response in each window. The time window with the largest absolute response magnitude was selected as the responding window, the response value in this window was used as the MF’s response. Response SNR was computed by dividing the response by baseline firing standard deviation. MFs with an absolute response SNR >3.5 and a mean baseline firing rate >2 Hz in a given state were defined as stimulus responsive in this state. MFs meeting this criterion in either state were defined as light-responsive MFs. MFs responsive to MF stimulation (n = 12) were identified manually based on spikes time-locked to the stimulation artifacts.

### Response discriminability quantified as d’

For each 100 ms time windows within the first 400 ms of stimulus presentation period, the across-trial firing rate mean and standard deviation were computed. We then randomly selected one baseline window independently from each trial, the across-trial baseline firing rate mean and standard deviation were computed using these windows:

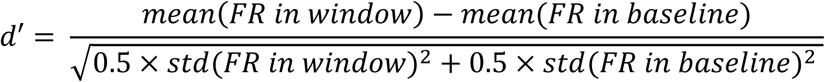

The maximum absolute d’ value across all time windows was selected as the d’ for the corresponding MF.

Response variability was quantified using Fano factor, computed for light-responsive MFs in their responsive state. Fano factor was computed in a 200 ms window, centered on the 100 ms responding window, extending 50 ms before and after the window. Spike counts were measured in this 200 ms. Fano factor was defined as the cross-trial variance of spike counts divided by the mean of spike counts.

### Logistic classifier for stimulus detection

To examine population-level stimulus discriminability, a logistic classifier (scikit-learn.linear_model.LogisticRegression, penalty = ‘l1’, solver = ‘saga’, scikit-learn 1.4.0) was trained separately for each session to discriminate the stimulus presentation period from the baseline period. The inverse regularization parameter C = 0.1 was chosen to promote sparse solutions appropriate for high-dimensional, low-sample-size neural population data. Activity from all recorded MFs in each session was used in this analysis. For each trial, spike counts were computed separately over the first 400 ms of stimulus presentation period and the 400 ms period immediately preceding stimulus onset, which served as the baseline period. Within each state, 15 trials were randomly withheld as the test set and the remaining trials were used for training. The classifier was evaluated on the test set, quantified using receiver operating characteristic (ROC) curves (scikit-learn.roc_curve) and the area under the ROC curve (AUC; scikit-learn.roc_auc_score). The cross-validation process was repeated 50 times, and the mean ROC AUC was taken as the measurement of classifier performance. As a control, stimulus and baseline labels in the training set were randomly shuffled before classifier training, while the test set labels remained unchanged. Classifier performance was then evaluated using the same cross-validation procedure.

### PCA on population sensory responses

Principal component analysis (PCA; scikit-learn.decomposition.PCA) was performed separately for each session, by taking the spike counts during the first 400 ms of stimulus presentation period across all individual trials (combining trials from both states) and all MFs. The population activity vector from each trial was projected into the three-dimensional neuron activity space constructed by the first three principal components (PCs). Each trial was represented as one point in the three-dimensional neuron activity space. The Euclidean distance between two points p and q in this space was computed as:

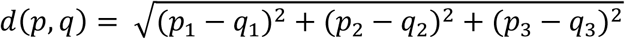

where *p*_i_ denotes the coordinate of point p along PCi. Across-state distances were computed for every stationary-locomotion trial pair. Within-state distances were computed for every pair of trials from the same state.

To compare the geometry of MF population activity across states, we computed the principal angles between two-dimensional activity subspaces occupied by the two states. Subspaces were identified by singular value decomposition (SVD; numpy.linalg.svd, NumPy 1.23.1). SVD was performed on the same population activity matrix used for PCA. The first two left singular vectors were used as basis vectors to define the basis of each state-specific two-dimensional subspace. Principal angles were computed using Bjorck-Golub algorithm: SVD was performed on the inner product of two sets of basis vectors, and the principal angles were obtained as the arccosine of the resulting singular values, reported in radians. For shuffle controls, trial indices were permuted to create two subspaces containing trials from both states and principal angles were then recomputed as described above.

### Signal correlation analysis

Within-state and across-states signal correlations were computed for each light-responsive MF to assess similarities in individual MF response temporal dynamics across states. Firing rates were computed using 100 ms sliding window (10 ms step), and the mean firing rate during the 1.2 s preceding stimulus onset was subtracted from each time point in the first 400 ms of stimulus window to construct the response vector. To compute across-state signal correlations, 30 trials were randomly chosen from each state, and the Pearson correlation coefficient was computed between two trial-averaged response vectors. For within-state signal correlations, the same analysis was conducted in the mean response vector of 30 randomly chosen trials and that of the remaining trials in the same state. Random sampling procedure was repeated 100 times, and correlation coefficients were averaged.

### PCA on trial-averaged sensory response temporal profiles

To uncover shared temporal patterns underlying individual MF response dynamics, we performed PCA on response vectors from all light-responsive MFs. We took the response vectors from 250 ms before to 400 ms after stimulus onset. Response vectors in stationary state from all stationary responsive MFs and response vectors in locomotion state from all locomotion responsive MFs were concatenated for this analysis. The analysis extracted a response direction component (PC1) and a dynamic component (PC2). Individual MF response vectors were projected into the PC space to extract their direction and dynamic components. We compared each MF’s direction component and dynamic component across states to further examine the state-specific response temporal dynamics.

### Population trajectory and subspace analysis

The first 400 ms of stimulus presentation period was divided into eight non-overlapping 50 ms time bins. Spike counts were computed in each time bin for each trial and MF. Spike counts across all trials were concatenated and used for PCA, separately for each session. Spike counts from individual trials were then projected into the PC space.

Trajectory Euclidean distances were computed between all pairs of single trial trajectories in three-dimensional PC space at each time point. Trial pairs from different states were used to compute across-state trajectory distance, and trial pairs from the same state were used to compute the within-state trajectory distance. Distances were averaged across pairs and time points.

Trajectory similarities were computed between trial-averaged trajectories in three-dimensional PC space, using cosine similarity:

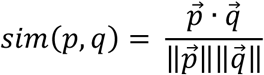

Where *p⃗* and *q⃗* are vectors containing trajectory coordinates flattened across PCs. Trajectories were mean-centered before analysis to remove the effect of trajectory offsets. For computing within-state trajectory similarity, trials in each state were randomly divided into two halves, and the mean trajectories of these two halves were used to compute cosine similarity. This procedure was repeated 50 times, and the mean similarity was taken as the within-state trajectory similarity. For pseudo-populations including MFs recorded across different sessions, trial-averaged spike counts were used to perform PCA. We performed bootstraps to select trials for each MF, by randomly selecting trials with replacement in each session for each state; the number of trials selected was based on the session with the smallest number of trials in each state. Trajectory similarity was computed similarly as described above. We repeated the bootstrapping procedure 50 times.

To further examine the geometry of MF population activity, principal angles were computed between two-dimensional activity subspaces occupied by the two behavioral states. We performed SVD using the spike-count array with spike counts from individual time bins to define the two-dimensional subspace for each state, and principal angles were calculated using the Bjorck-Golub algorithm as described above. Shuffle controls were performed by permuting trial indices to define subspaces containing MF activity from both states.

### Quantification of response selectivity

For each stimulus-responsive MF and each trial, baseline firing rate was computed as the spike count from −5,000 to −200 ms relative to stimulus onset divided by the interval duration. Stimulus-evoked responses were computed in eight consecutive 50 ms bins spanning the first 400 ms of stimulus presentation period by subtracting the trial-specific baseline firing rate from the firing rate in each bin.

For each responsive MF, a two-way mixed-design ANOVA was performed on single-trial, single-bin responses with time bin as the within-trial factor, behavioral state (stationary or locomotion) as the between-trial factor, and individual trials as the subject term (pingouin.mixed_anova, pingouin 0.5.5):

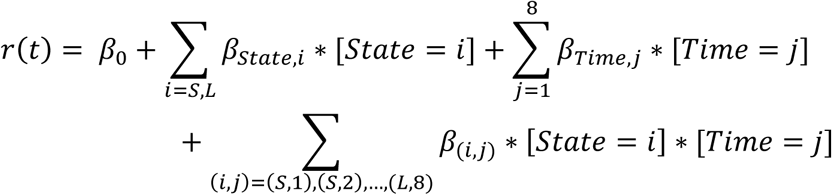

Greenhouse–Geisser correction was applied. Uncorrected p values were recorded for the main effects of state and time bin and for the state × time bin interaction. P values for each effect were corrected across all responsive MFs using the Benjamini–Hochberg false-discovery-rate procedure (statsmodels.stats.multitest.fdrcorrection).

To quantify whether the temporal profile of the stimulus response reversed across states, we computed an inversion index for each responsive MF. Trial-averaged response vectors across the eight bins were computed separately for each state. The inversion index was defined as the negative cosine similarity between the two response vectors:

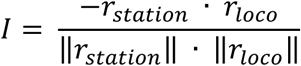

Inversion index values approaching +1 indicate temporally inverted responses across states, values approaching −1 indicate aligned responses. Significance was assessed using 500 permutations of trial labels. The pooled set of stationary and locomotion trials was randomly repartitioned into two groups matching the original sizes, and the inversion index was recomputed. The one-sided p value was obtained as (1 + *number of permutations with* *I*_perm_ ≥ *I*_observed_) / (500 + 1). An MF was considered to exhibit nonlinear mixed selectivity if it showed a significant state × time bin interaction (FDR-corrected), a significant state effect (FDR-corrected) or a significantly positive inversion index (permutation p < 0.05 and I > 0).

To determine whether state-dependent changes in stimulus responses could be described by a multiplicative scaling, a non-negative multiplicative gain model was fit using the trial-averaged response. Responses were recomputed in 31 overlapping 100 ms windows (10 ms step) spanning the first 400 ms of stimulus presentation period and then averaged across trials separately for each state. The gain was defined as the non-negative least-squares scalar:

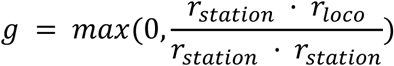

Model fitting was quantified using the uncentered coefficient of determination (R^2^):

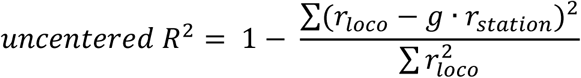

Uncentered R^2^ quantified the proportion of the locomotion response being accounted for by the gain-scaled stationary response. Uncentered R^2^ values range from 0 to 1, with larger values indicating better agreement with a single multiplicative gain factor (gain-like modulation) and smaller values indicating greater deviation from this model (reconfiguration).

### Trajectory comparison for nonlinear mixed-selective MF subpopulations

To assess how MF reconfiguration affected population trajectories, nonlinear mixed-selective MFs were ranked by their uncentered R^2^ values. The 20 MFs with the largest uncentered R^2^ values were first selected to form the initial subpopulation without reconfigured MFs. To generate subpopulations containing increasing numbers of reconfigured MFs, these MFs were replaced sequentially by MFs with the smallest uncentered R^2^ values. Specifically, the MF with the largest uncentered R^2^ value was replaced by the MF with the smallest uncentered R^2^ value to form a subpopulation with one reconfigured MF. The two MFs with the largest uncentered R^2^ values were then replaced by the two MFs with the smallest uncentered R^2^ values to form a subpopulation with two reconfigured MFs, and this cumulative replacement procedure was continued until 21 subpopulations, containing 0-20 reconfigured MFs, were constructed. For each subpopulation, trajectory similarities were computed using the pseudo-population method described above.

### Statistics and reproducibility

Statistical tests and sample sizes are reported in the figure legend as appropriate. All statistical tests were performed in Python (scipy.stats.ttest_rel, paired t-test; scipy.stats.ttest_ind, Welch’s unpaired t-test; scipy.stats.pearsonr, Pearson correlation; pingouin.mixed_anova, two-way mixed ANOVA; statsmodels.stats.multitest.fdrcorrection, Benjamini-Hochberg correction; statsmodels.formula.api.mixedlm, two-factor linear mixed effects model; scipy.stats.mannwhitneyu, Mann-Whitney U test). Benjamini–Hochberg false-discovery-rate correction was applied only when identifying MFs with significant state, time-bin or interaction effects (see “Light stimulus response identification and categorization”). Other p values are uncorrected. All tests were two-sided unless otherwise stated. Parametric tests assumed approximately normally distributed data, which was not formally tested; the Mann–Whitney U test, which does not assume normality, was used where noted. A p value less than 0.05 was considered significant (*) with smaller p values indicated by more asterisks (p < 0.01 = **, p < 0.001 = ***, p < 0.0001 = ****). No randomization was used, and data collections and analyses were not performed blind to the experimental conditions of the experiment, however, our experimental design provided within-animal controls. One mouse was excluded from the MF-stimulation training group due to sensitization to optogenetic stimulation with stimulation-triggered eyelid movements. One mouse in the Extended Data Fig. 9 asymptote analysis was lost after the transfer day because of cerebellar damage during a recording session; its earlier data are included. All analyses were performed with automated scripts applied across conditions and were therefore not subjected to experimenter bias.

## Data availability

Data available on reasonable request from the corresponding author.

## Code availability

Analysis scripts of this study will be available via GitHub upon publication.

## Acknowledgments

This study was supported by grants to JFM from the National Institutes of Health (grant no. R01MH093727 and R01NS142192). We thank A. Sanchez-Lopez and F. Naveros for technical support. We thank S. Kyranakis for help with analysis. We thank F. Qian and Medina lab members for helpful discussions.

## Author contributions

X.C. and J.F.M. designed the experiments. J.F.M. supervised the project. X.C. conducted all the experiments and analyzed and curated all original data collected for this publication. X.C. made all figures. X.C. and J.F.M. wrote the original draft of the paper.

## Additional information

**Supplementary information** is available for this paper.

**Correspondence and requests for materials** should be addressed to J.F.M.

---

**Extended Data Fig. 1.**
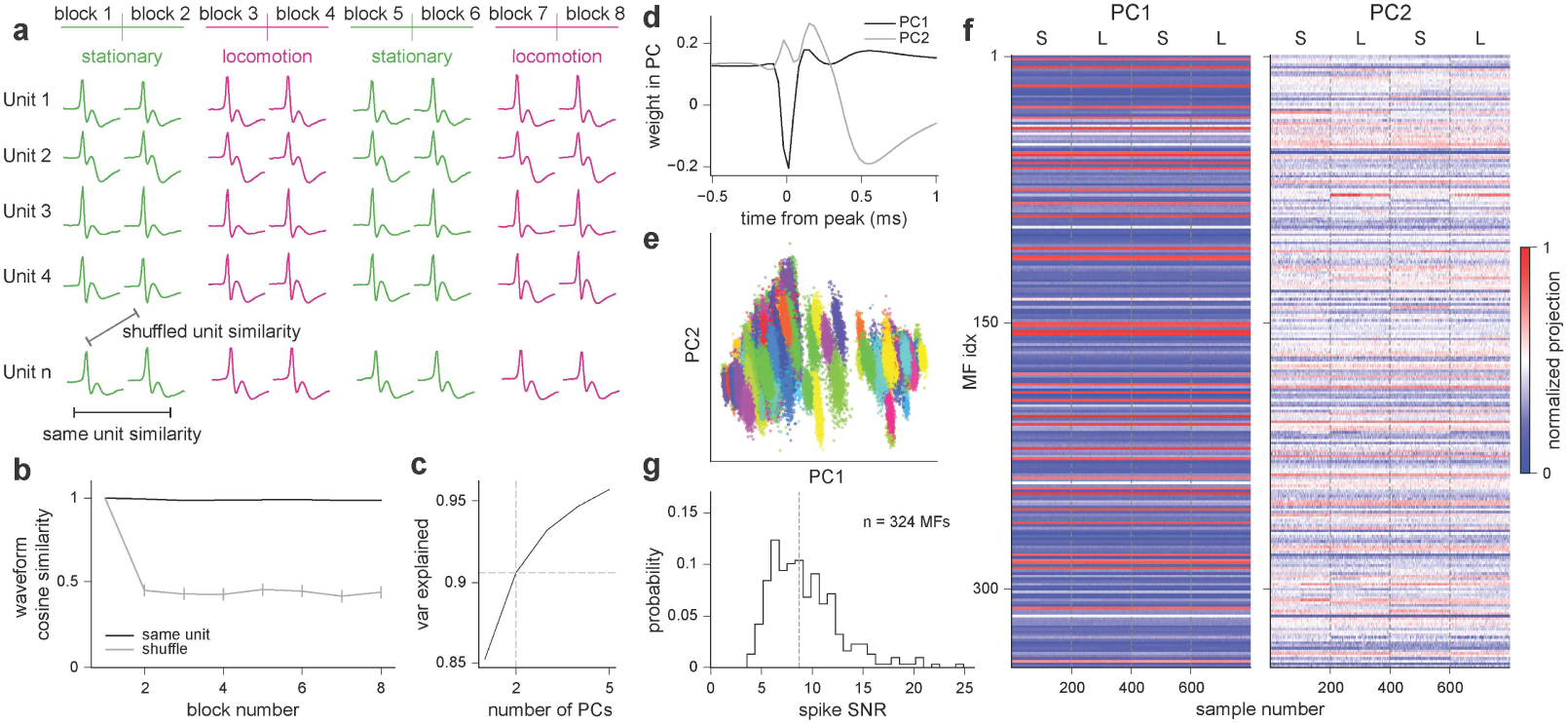
MFs had high SNR and stable waveforms throughout the session. Accurate spike sorting and unit identification are required for interpreting state-dependent changes in MF activity. To verify that the same single units were tracked across state transitions throughout each recording session, we combined automated spike sorting with manual curation based on waveform stability and SNR and then performed an independent stability analysis. **a**, Waveform stability analysis. Each recording session was divided into 8 blocks comprising equal number of trials (green: stationary blocks, magenta: locomotion blocks). Within each block, the median spike waveform was computed for each MF. Waveform similarity was quantified as the cosine similarity between the median waveforms of the same MF across blocks. For the shuffle control, MF identities were randomly permuted within each block before computing cosine similarities. **b**, Waveform similarity between the first block and each subsequent block across the session. Error bars indicate s.e.m. Same-unit waveform similarity (black line) remained high and stable across all blocks, significantly exceeding shuffle control levels (grey line) throughout the session. **c,d**, Extraction of common waveform features using PCA. PCA loadings were computed from the median waveforms generated from 10 randomly sampled spikes from each of 800 consecutive time periods spanning the session. **c**, Waveform variance explained by top 5 PCs. **d**, Waveform features (loadings) captured by the first 2 PCs (PC1, 85.22% variance explained; PC2, 5.37% variance explained). **e**, Spike waveform samples projected onto PC space. Dots with the same color represent samples from the same MF. Spike waveforms from the same MF formed tight clusters in PC space, while waveforms from different MFs occupied distinct regions. **f**, Temporal evolution of MF waveform projections on PC1 (left) and PC2 (right) across the recording session. Vertical dashed lines indicate transitions between blocks. Waveform projections were distinct across MFs while remaining stable within individual MFs despite behavioral state changes. **g**, Distribution of spike SNR for all analyzed MFs. Vertical dashed line indicates median SNR (8.68). All units exhibited high signal quality. Together, these analyses show that MF waveforms were stable and remained well isolated throughout the entire recording session.

**Extended Data Fig. 2.**
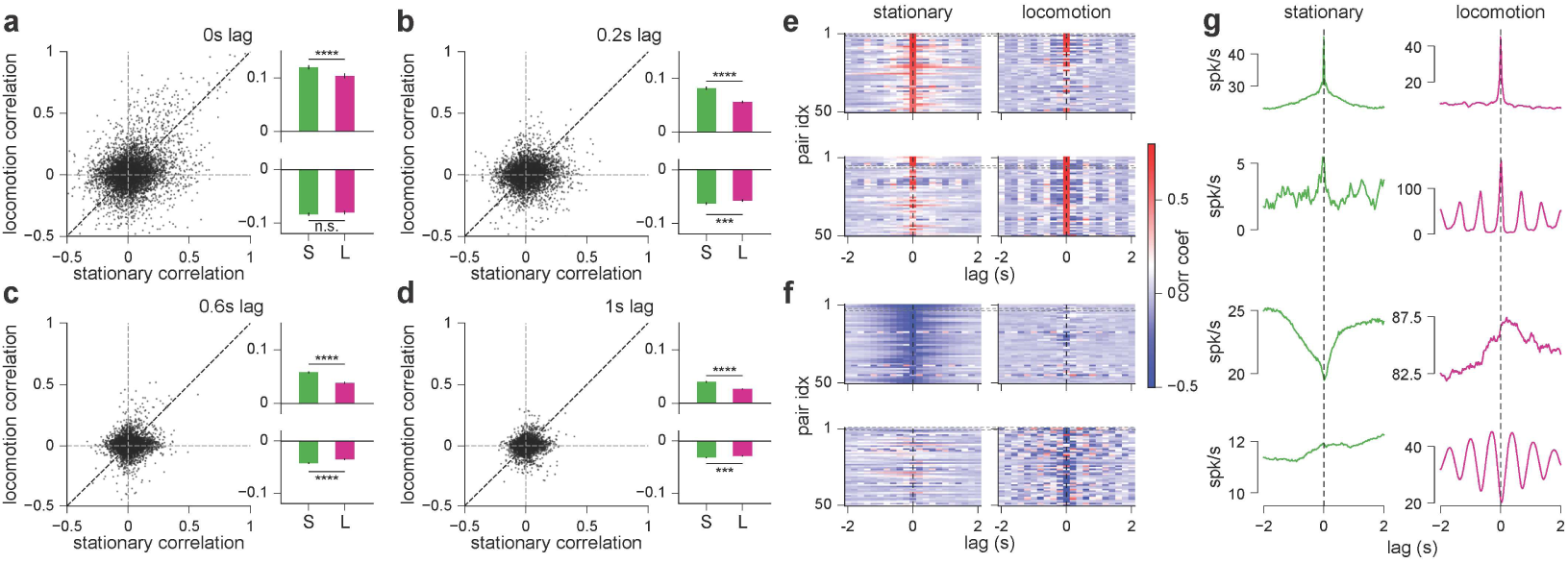
Baseline MF activity is more correlated in the stationary state. To gain further insight into state-dependent changes in MF population activity, we quantified pairwise firing rate correlations in the baseline period during stationary and locomotion states as a function of time lag, separately for positively and negatively correlated MF pairs. **a-d**, Comparison of baseline firing rate correlations with different time lags for all MF pairs (n = 6,368 pairs) in stationary versus locomotion states. Statistical comparisons used two-sided Welch’s unpaired t-tests (pairs were classified as positively or negatively correlated separately in each state, so the groups contain different pairs), with effect sizes reported as Cohen’s d: 0-s lag (**a**, p < 0.0001, d = −0.127, positive; p = 0.0934, d = 0.0445, negative); 0.2-s lag (**b**, p < 0.0001, d = −0.365, positive; p = 4.46×10^−4^, d = 0.0915, negative); 0.6-s lag (**c**, p < 0.0001, d = −0.364, positive; p < 0.0001, d = 0.184, negative); 1-s lag (**d**, p < 0.0001, d = −0.373, positive; p = 2.94×10^−4^, d = 0.0961, negative). Left: scatter plots showing correlations for individual MF pairs in the stationary and locomotion states. Right: bar plots summarizing positive (top) and negative correlations (bottom) between the MF pairs shown on the left. Error bars indicate 95% confidence interval. Correlation in locomotion state was lower than in stationary state at all time lags. **e**,**f**, Firing rate cross-correlation matrices in the stationary (left) and locomotion (right) states for the 50 MF pairs with the largest positive (**e**) or negative (**f**) correlation coefficient at any time lag. Pairs were selected separately in the stationary (top, **e**, **f**) and locomotion (bottom, **e**,**f**) states but displayed in both states. Highly-correlated MF pairs showed broader temporal correlations in the stationary state, similar to what was observed across the whole population. **g**, Crosscorrelograms from 4 example MF pairs in the stationary (left, green) and locomotion (right, magenta) states. Examples were selected from highly correlated pairs indicated by horizontal dashed rectangles in **e**,**f**. Together, these analyses show that positive and negative firing rate correlations between MF pairs were stronger and more prolonged in the stationary state, and were reduced and decayed more rapidly during locomotion.

**Extended Data Fig. 3.**
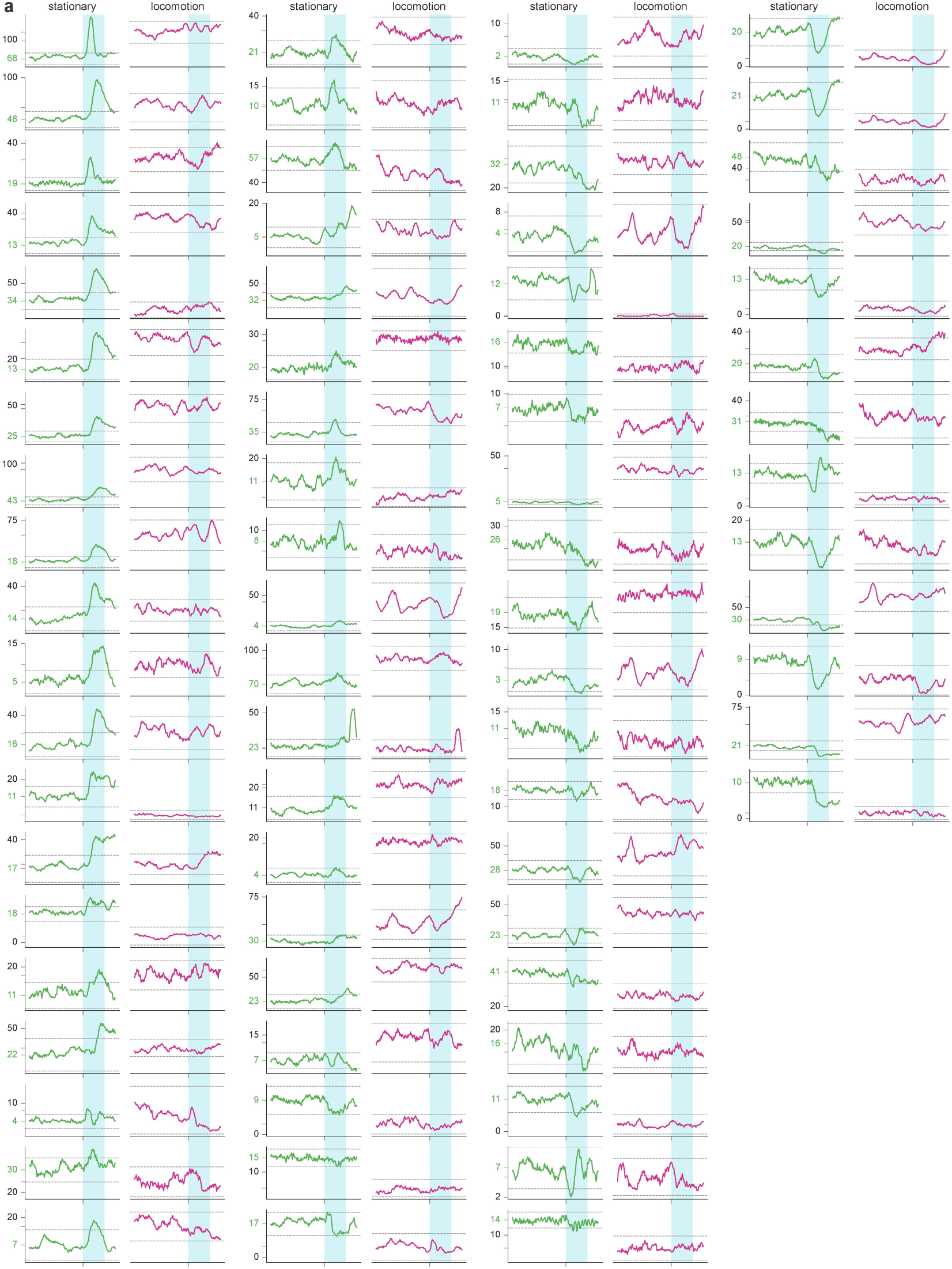
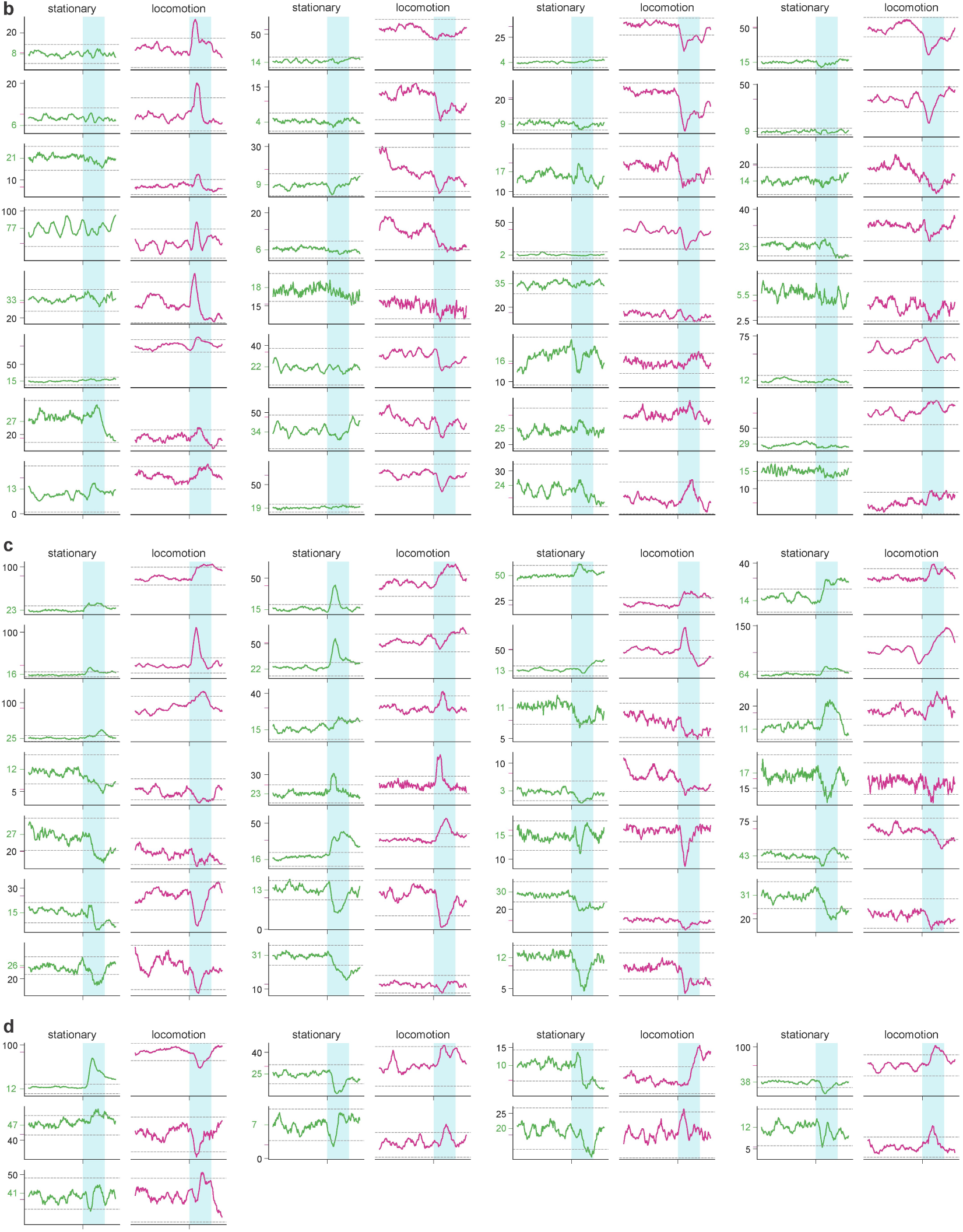
Responses of all individual MFs in stationary and locomotion states. To highlight the diversity of response profiles, we separated MFs into 4 categories and displayed side-by-side their trial-averaged firing rates during stationary and locomotion states. **a-d**, Mean firing rate (FR) responses of individual MFs in the stationary (green) and locomotion (magenta) states. FR was computed in 100 ms sliding windows with 10 ms steps, averaged across all trials within each state. Colored y-axis tickmarks indicate the average baseline FR in the stationary (green) and locomotion (magenta) states. Blue shaded regions indicate light stimulus presentation period. Horizontal dashed lines indicate baseline FR +/- 3.5-fold baseline firing std, which was used to define a significant response. MFs were separated into 4 categories: **a**, stim-S only: responsive to light stimulus only in stationary state. **b**, stim-L only: responsive to light stimulus only in locomotion state. **c**, stim-same: responsive to light stimulus in both states, in the same direction. **d**, stim-inv: responsive to light stimulus in both states, in opposite directions.

**Extended Data Fig. 4.**
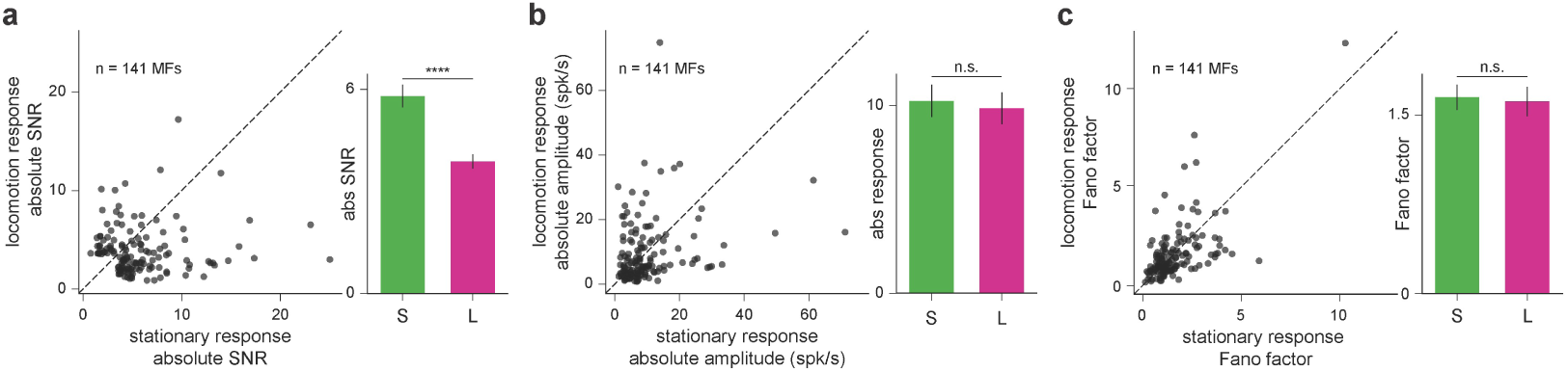
MF response properties underlying reduced d’ during locomotion. To determine why d’ of individual MFs was lower during locomotion, we compared the response SNR, amplitude, and Fano factor of responsive MFs in both behavioral states. **a-c**, Comparison of response quality in stationary versus locomotion states for all MFs responsive in at least one state (n = 141 MFs). Response quality was quantified using |SNR| (**a**), response amplitude (**b**), and response Fano factor (**c**). Response amplitude was computed as the absolute value of the largest firing rate deviation from baseline during the stimulus presentation period. Response |SNR| was computed as the response amplitude divided by baseline firing std in a 12 s window before the stimulus presentation. Response Fano factor was computed as the cross-trial spike count variance divided by the mean spike count in a 200 ms window centered on the 100 ms window used to measure response amplitude. Left: scatter plots showing values for individual MFs. Right: bar plots summarizing the changes in the stationary (green) versus locomotion (magenta) states. Error bars indicate s.e.m. Together, these analyses show that the response amplitude and trial-to-trial reliability of individual MFs were comparable across states (two-sided paired t-test: p = 0.706, response amplitude; p = 0.735, Fano factor), whereas |SNR| was lower during locomotion (two-sided paired t-test: p < 0.0001) due to increased firing variability in the baseline period.

**Extended Data Fig. 5.**
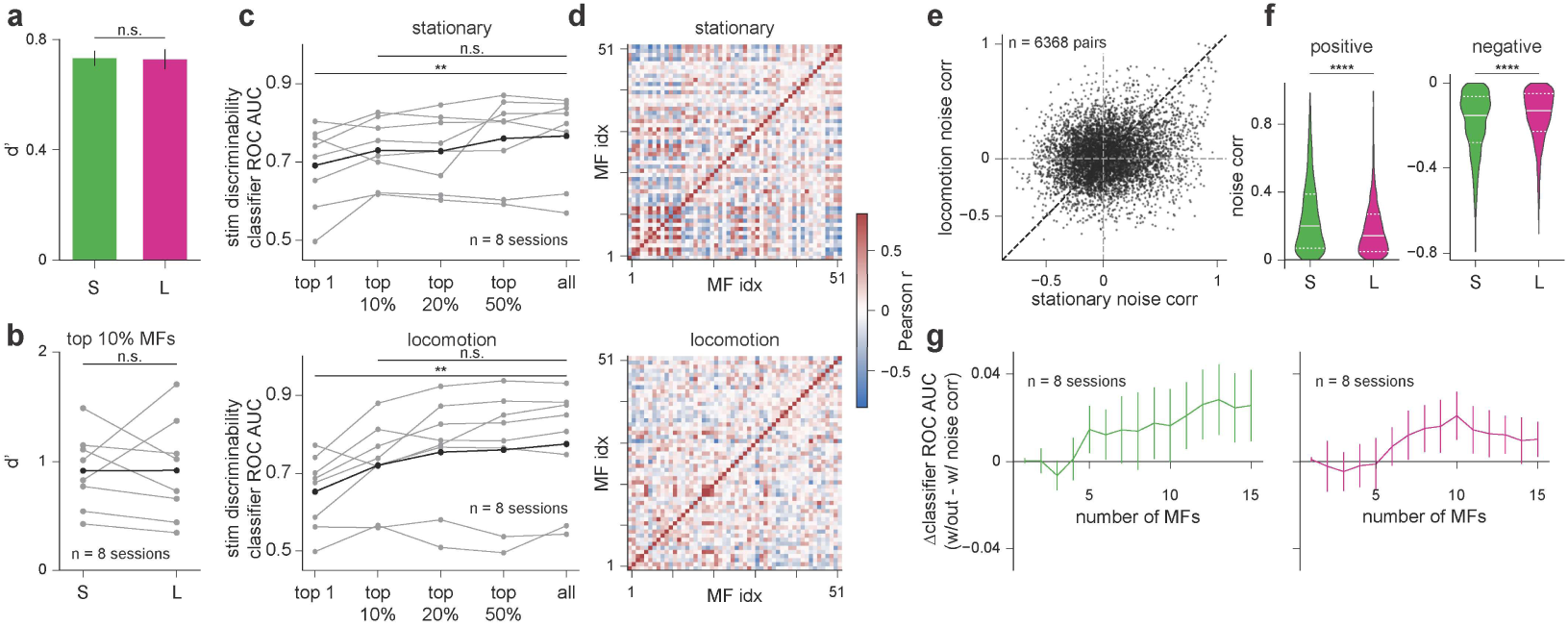
Decoding depends on most informative MFs and noise correlations. To understand how population-level stimulus decoding can remain comparable across states despite the significant reduction of d’ during locomotion in many individual MFs, we performed the following analyses: **a**, Comparison of d’ values for MFs responsive in the stationary state versus MFs responsive in the locomotion state. Stimulus discriminability among responsive MFs was comparable across states (two-sided Welch’s unpaired t-test: p = 0.931; n = 109 MFs, stationary; n = 68 MFs, locomotion), suggesting that the lower d’ during locomotion in many individual MFs was accompanied by fewer responsive MFs, rather than by weaker discriminability among the MFs that remained responsive. **b**, The average d’ of the top 10% most informative MFs identified separately for each state in each session was comparable across states (two-sided paired t-test: p = 0.617, stationary vs locomotion; n = 8 sessions). Black line and symbols indicate average across sessions. **c**, Decoding performance was assessed by training logistic classifiers to discriminate between the light stimulus and baseline periods using populations with different fractions of the most informative MFs in stationary (top) and locomotion (bottom) states. MFs were ranked by their d’ independently within each state and session. Using the top 10% MFs in each session was sufficient to reach decoder performance comparable to that obtained using all MFs in both stationary (top, two-sided paired t-test: p = 9.12×10^−3^, top 1-vs-all; p = 0.169, top 10%-vs-all; n = 8 sessions) and locomotion states (bottom, two-sided paired t-test: p = 2.28×10^−3^, top 1-vs-all; p = 0.0556, top 10%-vs-all; n = 8 sessions). Black lines and symbols indicate average across sessions. **d**, Noise correlation matrix from an example recording session during stationary (top) and locomotion (bottom) states. Noise correlation between each pair of MFs was computed from their individual trial spike counts in the stimulus window, after subtracting their respective trial-averaged spike counts. **e**, Comparison of noise correlations for all MF pairs in stationary versus locomotion states (n = 6,368 pairs). **f**, Pairwise noise correlations were stronger in magnitude in the stationary state for both positively (left) and negatively (right) correlated pairs (two-sided Welch’s unpaired t-tests, because pairs were classified as positively or negatively correlated separately in each state, with effect sizes reported as Cohen’s d: positive pairs, p < 0.0001, d = −0.395; negative pairs, p < 0.0001, d = 0.239). Solid white lines show median, dotted white lines show 25 and 75 percentiles. **g**, Change in stimulus decoder performance after removing noise correlations by shuffling trial labels, shown as a function of the number of MFs used to train the decoder in stationary (left, green) and locomotion (right, magenta) states. Error bars show s.e.m.; n = 8 sessions. Removing noise correlations produced a small increase in decoding performance for larger MF populations in both states. Together, these analyses suggest that comparable population-level stimulus decoding across behavioral states can be supported by a small subset of highly informative MFs with similar discriminability, while reduced noise correlations during locomotion may further improve population coding efficiency.

**Extended Data Fig. 6.**
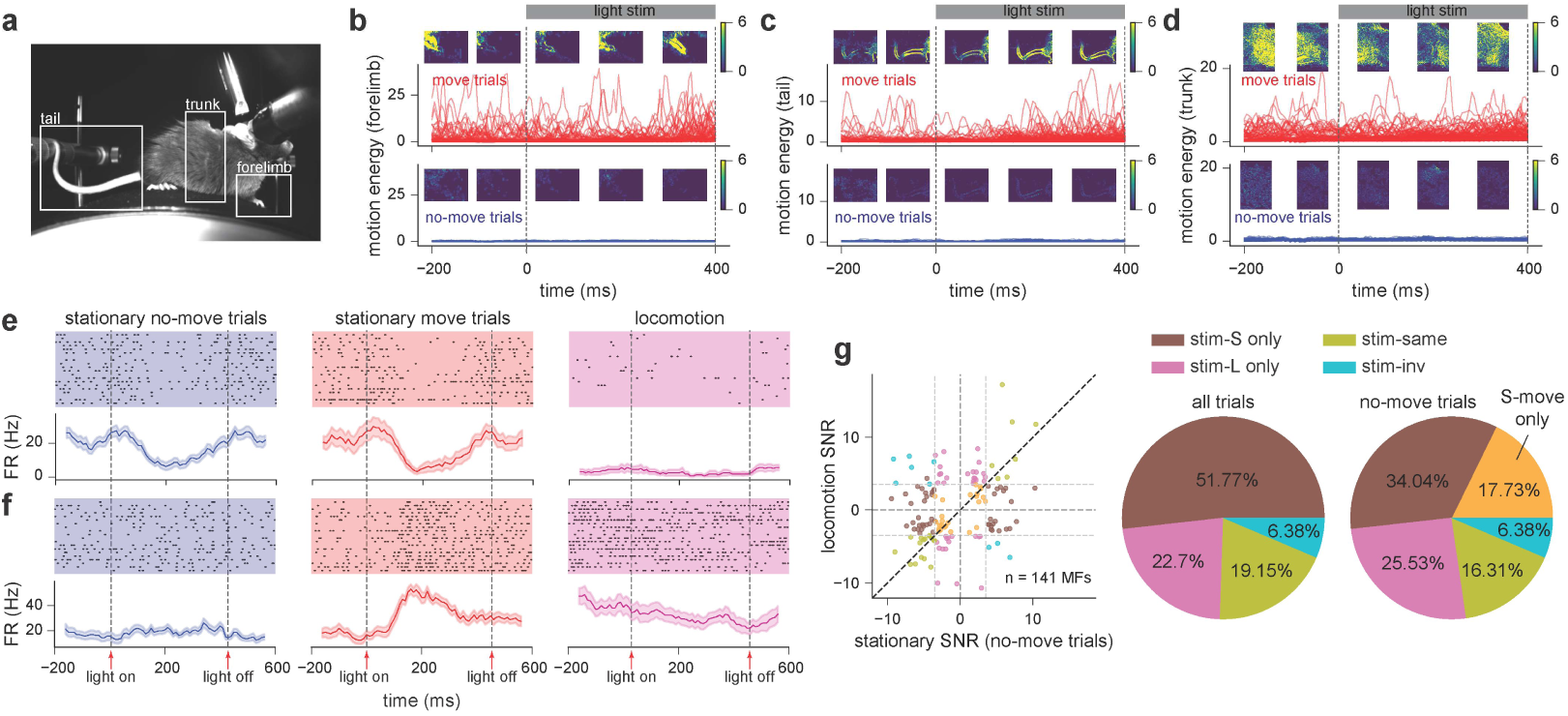
Body movements do not account for state-dependent MF responses. We assessed how small body movements impact MF responses in the stationary state and determined whether state-dependent response differences remained after excluding stationary trials with detectable movements. **a,** Body movements were monitored with an infrared-illuminated high-speed camera positioned on the right side of the mouse. Three regions of interest (ROIs) were manually defined in each session to capture movements of the forelimb, tail and trunk. The motion energy in each video frame was calculated separately for the 3 ROIs by first computing the absolute change in intensity between consecutive frames for each pixel and then averaging these values across all pixels within the corresponding ROI. **b-d,** Motion-energy for the forelimb ROI (**b**), tail ROI (**c**) and trunk ROI (**d**) during ‘move’ (top) and ‘no-move’ trials (bottom) in the stationary state. ‘No-move’ trials were defined as trials in which motion energy remained below the movement threshold (forelimb: 1.0; tail: 0.8; trunk: 1.5) in all three ROIs during the period from 200 ms before to 400 ms after light stimulus onset. Insets show motion energy within each ROI at −100, 0, 100, 200 and 300 ms relative to light stimulus onset for an example ‘move’ trial (top) and an example ‘no-move’ trial (bottom). The threshold criterion effectively separated trials with and without overt body movements. **e,f,** Spike rasters (Top) and mean firing rate traces (Bottom) for an example movement-independent MF with similar responses in stationary ‘move’ and ‘no-move’ trials (**e**) and an example ‘S-move only’ MF with a response only in stationary ‘move’ trials (**f**). **g**, Analysis of MF response categories when the response in the stationary state was computed using either all trials or only ‘no-move’ trials. MFs were classified as responding only in the stationary state (‘stim-S only’), only during locomotion (‘stim-L only’), in the same direction in both states (‘stim-same’), or in opposite directions (‘stim-inv’). The scatterplot compares response SNR during locomotion and stationary ‘no-move’ trials for all responsive MFs (n = 141). Each dot represents one MF, colored according to its response category. MFs responding only during stationary ‘move’ trials are shown in orange (‘S-move only’). Dashed lines indicate SNR thresholds for significant responses. The pie charts show the fractions of MFs in each response category when stationary responses were assessed using all trials (middle) or only ‘no-move’ trials (right). MFs responding only during stationary ‘move’ trials are included in the ‘stim-S only’ category in the middle pie chart but shown separately in orange in the right pie chart. State-dependent differences in the responses of most MFs remained after stationary ‘move’ trials were excluded from the analysis, indicating that these differences cannot be attributed solely to body movements.

**Extended Data Fig. 7.**
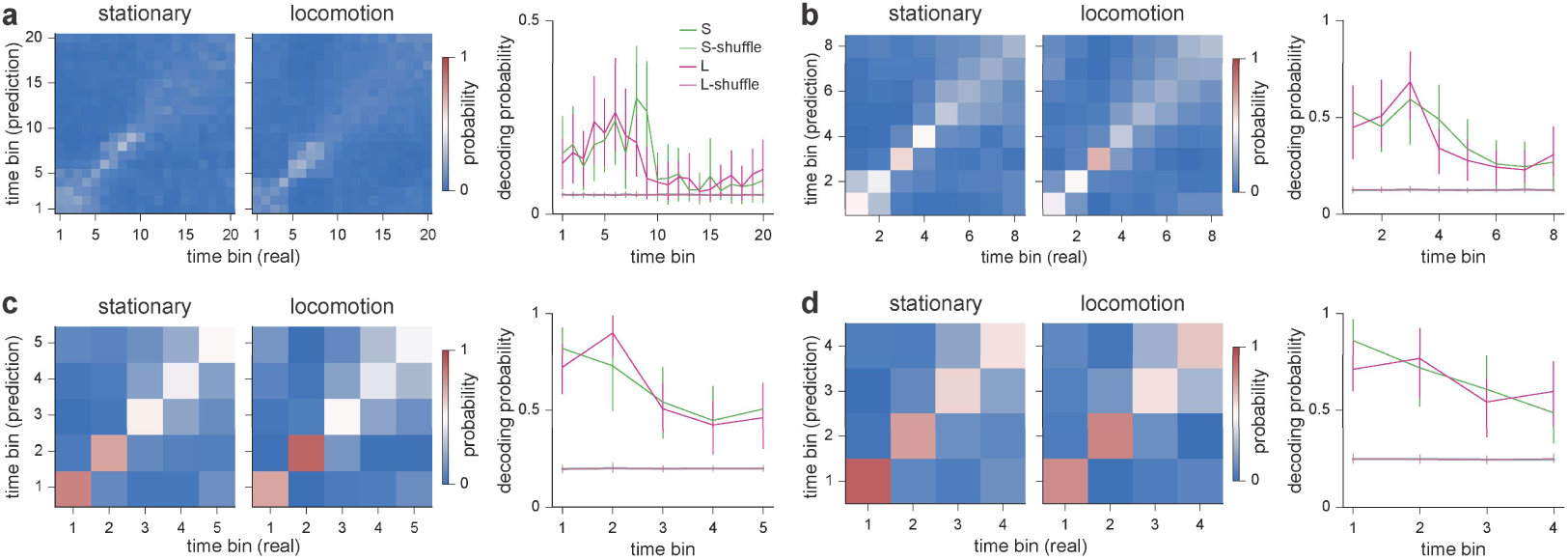
MF population activity encodes stimulus time. To determine whether MF response dynamics contained information about elapsed stimulus time, we trained decoders to predict time bins within the first 400-ms stimulus presentation period. **a-d**, An LDA decoder was trained separately for each behavioral state using the pseudo-population activity of MFs modulated in the corresponding state (n = 109 MFs, stationary; n = 68 MFs, locomotion) to decode the time bin within the first 400-ms stimulus presentation period. The first 400-ms stimulus presentation period was divided into non-overlapping bins of 20 ms (**a**), 50 ms (**b**) 80 ms (**c**) or 100 ms (**d**). Decoder performance was evaluated for each time bin separately using repeated random trial-holdout cross validation. Left: confusion matrices showing, for each bin of the stimulus presentation period, how often the decoder assigned the MF pseudo-population response to each possible stimulus time bin in the stationary (left) and locomotion (right) states. Right: probability of each time bin being decoded correctly in stationary (green) and locomotion (magenta) states. Lighter-colored lines show shuffling controls. Error bars show 95% confidence intervals. Together, these analyses show that MF population activity encoded elapsed stimulus time, with reliable decoding at temporal resolutions of 50 ms and longer in both behavioral states.

**Extended Data Fig. 8.**
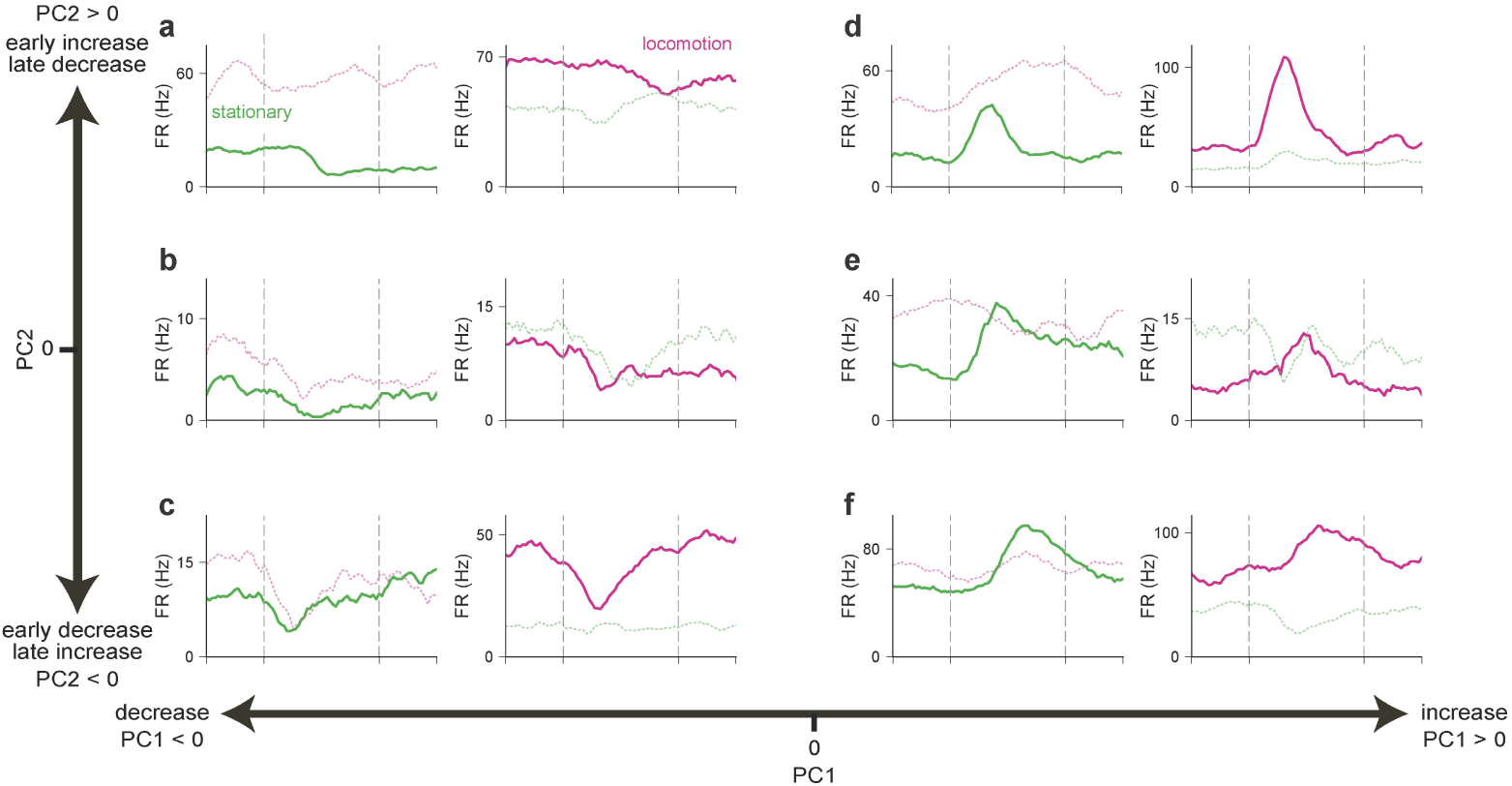
Temporal features of individual MF responses revealed by PCA. Individual MF responses showed diverse temporal profiles with distinct projections onto the principal components. To interpret how these low-dimensional projections were related to response dynamics, we examined example MFs from different regions of the PC1-PC2 space. **a-f**, Responses of 12 example MFs selected to span negative (**a-c**) or positive (**d-f**) PC1 values and positive (**a,d**), near-zero (**b,e**), or negative (**c,f**) PC2 values. Each plot shows the trial-averaged firing rate of one MF during stationary (green) and locomotion (magenta) trials. The solid trace indicates the response used to compute the PC1 and PC2 projections and to position that example MF in PC space; the dashed trace shows the response of the same MF in the other behavioral state for comparison. Dashed vertical lines indicate stimulus onset and offset. Together, the first two principal components captured interpretable features of response dynamics: PC1 primarily captured response direction, with negative values corresponding to decreases in firing rate and positive values corresponding to increases in firing rate. PC2 captured differences in the response temporal profile in a manner that depended on response direction, with positive PC2 values corresponding to early-onset increases or late-onset decreases in firing rate, and negative PC2 values corresponding to late-onset increases or early-onset decreases in firing rate.

**Extended Data Fig. 9.**
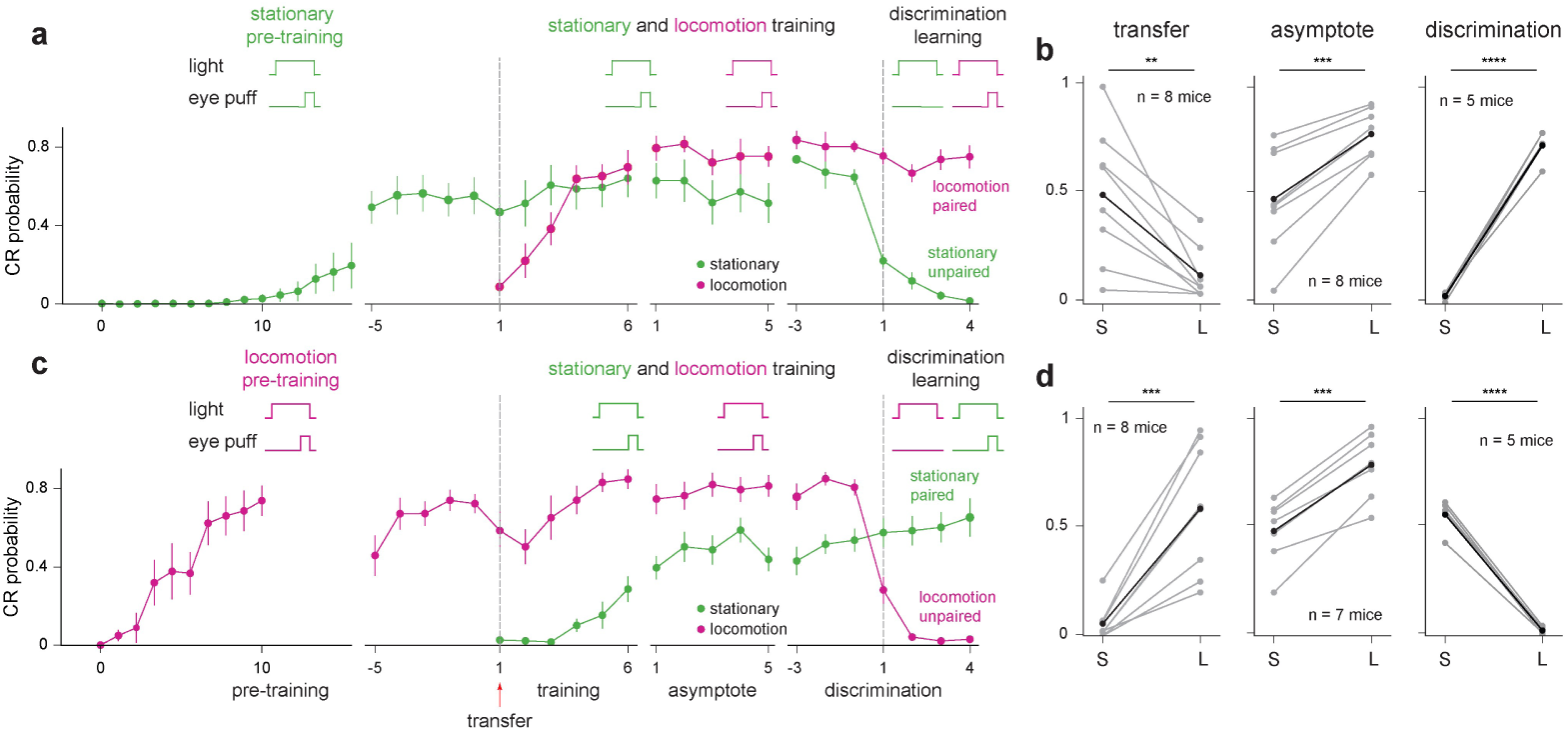
Mice learn to discriminate regardless of initial paired state. Previous work has shown that behavioral state can affect the rate and asymptotic level of eyeblink conditioning. We therefore separated pre-trained mice into different groups according to initial paired state, and trained a separate group of mice on discrimination with each state as the unpaired state, to test whether differences in training history and performance could explain poor transfer across states or account for the emergence of state-specific discrimination. **a**, Context-dependent learning and performance for mice pre-trained in the stationary state (left, n = 8 mice) and discrimination learning in a separate group of mice trained with unpaired trials in the stationary state and paired trials in the locomotion state (right, n = 5 mice). Schematics showing stimulus presentations (top) and CR probability (bottom) across training phases in stationary (green) and locomotion (magenta) states. Left vertical dashed line indicates the transfer day used to assess generalization of learning across states. Right vertical dashed line indicates the first day of discrimination training. Error bars show s.e.m. **b**, Comparison of CR performance in stationary versus locomotion states at transfer day (left, two-sided paired t-test: p = 5.83×10^−3^, n = 8 mice), asymptote (middle, two-sided paired t-test: p = 3.73×10^−4^, n = 8 mice) and last 3 days of the discrimination phase (right, two-sided paired t-test: p < 0.0001, n = 5 mice). **c,d**, Same as **a,b** but for mice pre-trained in the locomotion state and for the same 5 mice as in a,b, trained with unpaired trials in the locomotion state and paired trials in the stationary state during the discrimination phase. Three of these mice started discrimination training with locomotion as the unpaired state and two with stationary as the unpaired state. Transfer day (two-sided paired t-test: p = 5.50×10^−4^, n = 8 mice); asymptote (two-sided paired t-test: p = 1.06×10^−4^, n = 7 mice; one mouse was lost after the transfer day because of cerebellar damage during a recording session and contributes no asymptote data); last 3 days of discrimination (two-sided paired t-test: p < 0.0001, n = 5 mice). Together, these analyses show that learned responses transferred poorly across behavioral states regardless of training history, and mice learned to express CRs selectively in the paired state during discrimination, even though locomotion was associated with faster conditioning and higher asymptotic CR performance.

